# Par-4 Orchestrates KEAPophagy to Drive Disulfidptosis-linked Necroptosis under Metabolic stress

**DOI:** 10.64898/2026.12.17.775049

**Authors:** Faisal Thayyullathil, Anees Rahman Cheratta, Siraj Pallichankandy, Karthikeyan Subburayan, Ameer Alakkal, Asma Alnuaimi, Sneha Thomas, Mehar Sultana, Nizar Drou, Muhammad Arshad, Vivek M. Rangnekar, Sehamuddin Galadari

## Abstract

Metabolic stress exposes selective vulnerabilities in cancer cells, yet the mechanisms linking nutrient limitation to regulated cell death remain incompletely understood. Here, we identify prostate apoptosis response-4 (Par-4) as a glucose-responsive regulator that coordinates autophagy-dependent disulfidptosis and necroptosis under nutrient deprivation. Glucose starvation induces Par-4-dependent KEAPophagy, a selective autophagic process that promotes KEAP1 degradation, leading to NRF2 stabilization and transcriptional upregulation of the cystine transporter SLC7A11. Activation of this Par-4-KEAPophagy-NRF2 axis enhances cystine uptake and drives cystine-derived disulfide stress, priming cells for necroptotic execution. Genetic or pharmacological inhibition of Par-4, essential KEAPophagy components, or NRF2-SLC7A11 signaling attenuates disulfide stress-associated necroptosis and restores cell viability under glucose limitation. These findings define an autophagy-dependent disulfidptotic-necroptotic cell death program that governs cancer cell sensitivity to metabolic stress, providing a mechanistic framework for therapeutic exploitation of nutrient deprivation in tumors.

## Introduction

Glucose metabolism involves a series of sophisticated biochemical pathways that convert nutrients into adenosine triphosphate (ATP), the primary energy currency of cells. Cancer cells exhibit elevated glucose uptake and a heightened dependence on aerobic glycolysis to sustain biosynthesis and energy production, a metabolic reprogramming known as the Warburg effect. [1–3] This glucose addiction distinguishes tumor cells from normal tissues and can render them selectively vulnerable to glucose starvation. [3] Glucose starvation imposes profound metabolic challenges in cancer cells by disrupting cellular metabolic homeostasis, leading to ATP depletion and sustained metabolic stress. [2, 4] In addition to limiting glycolytic energy production, glucose starvation compromises flux through the pentose phosphate pathway (PPP), thereby reducing NADPH availability and weakening cellular antioxidant capacity. [5] Accordingly, targeting glucose metabolism or uptake, for example, using glycolysis inhibitors or inhibiting glucose transporters such as GLUT1 has emerged as a potential therapeutic strategy. [6, 7] However, sensitivity to glucose starvation varies widely across cancer types, underscoring the need to define the molecular pathways that determine susceptibility to metabolic stress-induced cell death.

Metabolic stress induced by glucose starvation severely compromises tumor cell bioenergetic homeostasis and engages multiple regulated cell death (RCD) pathways. [8–11] Glucose limitation activates autophagy as an early adaptive response to sustain energy and remove damaged organelles, yet prolonged or dysregulated autophagy can contribute to autophagy-dependent cell death or cooperate with apoptotic signaling. [12] Under conditions in which apoptotic checkpoints are disabled, metabolic stress also favors necroptosis through receptor-interacting serine/threonine-protein kinase 1 (RIPK1)-receptor-interacting serine/threonine-protein kinase 3 (RIPK3)-mixed lineage kinase domain-like pseudokinase (MLKL) signaling, linking nutrient stress to inflammatory lytic death. [13] More recently, glucose starvation has been identified as a key permissive condition for disulfidptosis, a redox-driven form of RCD triggered by cystine-dependent actin disulfide stress in solute carrier family 7 member 11 (SLC7A11)-high cells. Disulfidptosis is characterized by catastrophic actin cytoskeletal collapse and is mechanistically distinct from apoptosis, necroptosis, and ferroptosis. [14] Notably, extensive crosstalk exists among these RCD pathways. [15] Autophagy can function as either a cytoprotective or pro-death process, modulating apoptotic, ferroptotic, and necroptotic signaling in a context-dependent manner. [16–18] In this study, we uncover a previously unrecognized role for autophagy in directly regulating disulfidptotic signaling through control of cellular redox homeostasis and cystine metabolism, and we define a mechanistic framework by which autophagy couples disulfidptosis to downstream necroptotic execution.

Prostate apoptosis response-4 (Par-4), encoded by the PAWR gene, is a tumor-suppressor protein with the unique ability to selectively induce apoptosis in cancer cells while sparing normal cells. [19] Despite its ubiquitous expression and evolutionary conservation, Par-4 is frequently depleted, mutated, or functionally inactivated across a wide range of human malignancies. [20–23] Loss of genetic material at chromosome 12q21, which harbors PAWR, has been reported in Wilms’ tumors and male germ cell tumors, [23–25] and genetic studies in mice further underscore its tumor-suppressive role, as Par-4 deficiency promotes spontaneous tumorigenesis, whereas Par-4 overexpression confers resistance to oncogene-driven cancers. [26, 27] Beyond its canonical role in apoptosis, accumulating evidence indicates that Par-4 engages in additional tumor-suppressive programs, including autophagy, ferroptosis, cellular senescence, and metastasis suppression. [28–32] However, whether Par-4 also governs alternative RCD pathways, such as necroptosis or disulfidptosis, and how these mechanisms contribute to its tumor-suppressive function, remains unexplored.

Nuclear factor erythroid 2-related factor 2 (NRF2) is a master regulator of cytoprotective stress responses in normal tissues; however, its persistent activation in tumor cells frequently promotes therapeutic resistance. [33, 34] Under basal conditions, NRF2 activity is restrained by Kelch-like ECH-associated protein 1 (KEAP1), which binds to NRF2 and targets it for proteasomal degradation, thereby maintaining low NRF2 levels. [35] Disruption of the KEAP1-NRF2 interaction, either through clinically relevant KEAP1 mutations or selective degradation of KEAP1, leads to aberrant NRF2 stabilization and enhanced drug resistance. [33, 36, 37] Here, we identify Par-4 as a key upstream regulator of this pathway, demonstrating that Par-4 promotes selective autophagic degradation of KEAP1 (KEAPophagy), resulting in activation of the NRF2-SLC7A11 axis. Under metabolic stress conditions, this Par-4-driven reprogramming converts otherwise cytoprotective NRF2 signaling into a disulfidptotic-necroptotic cell death program.

## Results

### Metabolic stress is associated with Par-4 induction and activation of cell death pathways

Here, we identify Par-4 as a glucose-responsive pro-death effector. We observed that glucose starvation in U87MG cells increased Par-4 expression in a time- and dose-dependent manner (Fig. 1A-B). Additionally, real-time PCR analysis confirmed that glucose starvation induced Par-4 mRNA expression (Fig. 1C). The kinetics of Par-4 induction paralleled both ATP loss and cell death (Fig. 1D-G). Moreover, cell death was independently validated by propidium iodide (PI)/FACS-based viability assays (Fig. 1H). Notably, glucose starvation-induced Par-4 expression and subsequent ATP depletion and cell death were recapitulated in multiple cancer cell lines, human cervical carcinoma (HeLa), human colorectal adenocarcinoma (Caco-2 and HT-29), human prostate carcinoma (PC3), and non-small-cell lung cancer (Calu-1), whereas human embryonic kidney cells (HEK-293) and human breast cancer (MCF7) remained refractory to Par-4 induction, cytotoxicity, and showed limited ATP depletion and cell death under identical conditions (Fig. 1I-K).

**Fig. 1:**
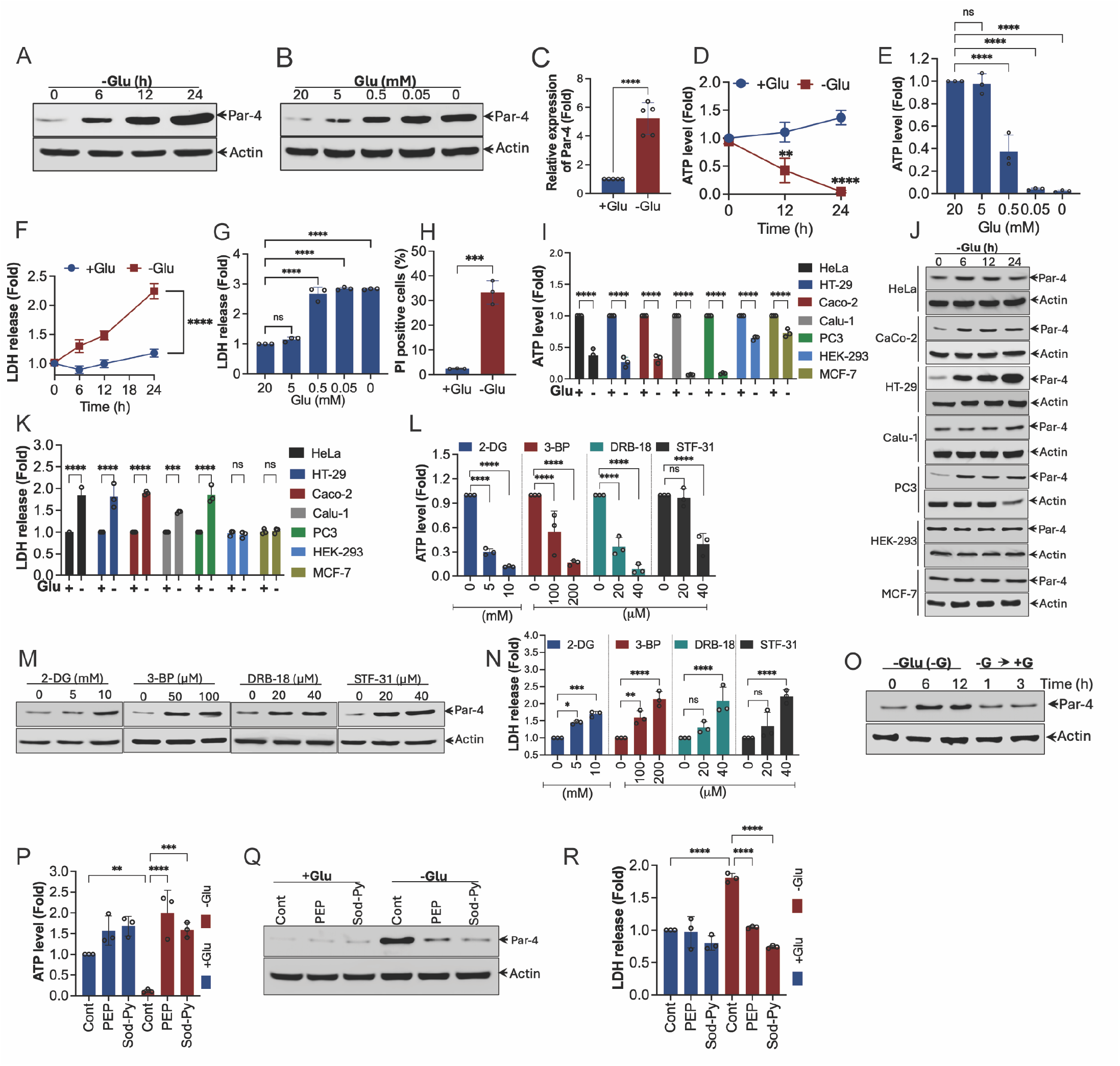
Par-4 is activated during glucose starvation-induced metabolic stress. (A) U87MG cells were incubated in glucose-free medium (-Glu) for the indicated times (h). Whole-cell lysates were prepared and subjected to WB for Par-4. Actin served as a loading control. (B) U87MG cells were cultured for 24 h in media containing the indicated glucose concentrations. Whole-cell lysates were analyzed by WB for Par-4. Actin served as a loading control. (C) Par-4 mRNA levels in U87MG cells following glucose starvation were quantified by qRT-PCR; expression was normalized to GAPDH. Data are mean ± SD (n = 5). ****p < 0.0001. (D and E) U87MG cells subjected to glucose starvation. ATP was measured at (D) the indicated starvation times and (E) after 24 h of culture at the indicated glucose concentrations. Data are mean ± SD (n = 3). **p < 0.01; ****p < 0.0001. (F and G) U87MG cells were subjected to glucose starvation for the indicated (F) times or (G) glucose concentrations. Cytotoxicity was quantified by LDH release and expressed as fold change relative to +Glu controls. Data are shown as mean ± SD (n = 3). ****p < 0.0001. (H) U87MG cells subjected to glucose starvation was stained with propidium iodide and analyzed by flow cytometry. (I-K) The indicated cell lines were subjected to 24 h glucose starvation. (I) Intracellular ATP was measured, (J) WB analysis of Par-4 expression, and (K) Cytotoxicity was measured by LDH release and expressed as fold vs +Glu. Data are mean ± SD (n = 3). ns = not significant; ***p < 0.001; ****p < 0.0001. (L-N) U87MG cells were treated with metabolic inhibitors as indicated. After the treatment, (L) ATP measurement, (M) WB analysis of Par-4 expression, and (N) LDH release were measured. Data are mean ± SD (n = 3). ns = not significant; *p < 0.05; **p < 0.01; ***p < 0.001; ****p < 0.0001. (O) U87MG cells were starved for 12 h and then replenished with glucose for the indicated times; Par-4 expression was assessed by WB. (P-R) U87MG cells were starved in the presence or absence of PEP or Sod-Py. (P) intracellular ATP, (Q) WB analysis of Par-4 expression, and (R) LDH release was measured. Data are mean ± SD (n = 3). **p < 0.01; ***p < 0.001; ****p < 0.0001.

To test whether energy stress drives Par-4 induction, we treated U87MG cells with the glycolytic inhibitors 2-Deoxy-d-glucose (2-DG), and 3-bromopyruvate (3-BP) or the glucose transporter antagonists DRB-18 and STF-31, under glucose-replete conditions. These treatments phenocopied glucose starvation, triggering ATP depletion, Par-4 upregulation, and cell death in U87MG cells and Caco-2 cells (Fig. 1L-N and Supplementary Fig. 1A-C). Importantly, transient glucose replenishment reversed Par-4 induction within hours (Fig. 1O), highlighting its acute metabolic sensitivity. Moreover, supplementation with glycolytic intermediates, phosphoenolpyruvate (PEP) and sodium pyruvate (Sod-Py) fully rescued ATP depletion and Par-4 induction and cell death (Fig. 1P-R, Supplementary Fig. 1D-E) in U87MG and Caco-2 cells. Together, these findings reveal a direct coupling between glucose-derived metabolic stress and Par-4-mediated cell death, positioning Par-4 as a key sensor of metabolic vulnerability in cancer cells.

### Genome-wide transcriptomic analysis links ER stress-associated processes to metabolic stress-induced Par-4 activation

The observation that metabolic stress induces Par-4 expression prompted us to perform a transcriptomic analysis to define the regulatory networks underlying this response. To this end, we conducted RNA-sequencing of wild-type U87MG (WT-U87MG) and Par-4 knockout U87MG (Par-4-KO-U87MG) cells generated by CRISPR/Cas9, following glucose starvation as a metabolic stressor.

Differential expression analysis revealed extensive transcriptional remodeling in both genotypes. Up on glucose starvation, WT-U87MG cells exhibited 9,328 differentially expressed genes (DEGs; 4,646 upregulated and 4,682 downregulated), whereas Par-4-KO-U87MG cells displayed 5,416 DEGs (2,704 upregulated and 2,712 downregulated) (Fig. 2A, Supplementary Table 1, and 2). These datasets were subsequently subjected to clustering and pathway enrichment analyses. KEGG pathway analysis revealed significant enrichment of multiple stress- and survival-related pathways, including protein processing in the ER, ferroptosis, legionellosis, cytokine-cytokine receptor interaction, and MAPK signaling (Fig. 2B). Among these, the ER protein processing pathway emerged as one of the most strongly enriched categories in both WT and Par-4-KO cells, indicating that ER stress represents a dominant transcriptional program triggered by metabolic stress. Notably, several pathways including nucleotide sugar biosynthesis, the p53 signaling pathway, amino sugar and nucleotide sugar metabolism, longevity-regulating pathways, and FoxO signaling were selectively enriched in Par-4-KO cells but not in WT cells. This pattern suggests that loss of Par-4 permits the activation of compensatory adaptive stress responses that are restrained in the presence of Par-4 (Fig. 2B).

**Fig. 2:**
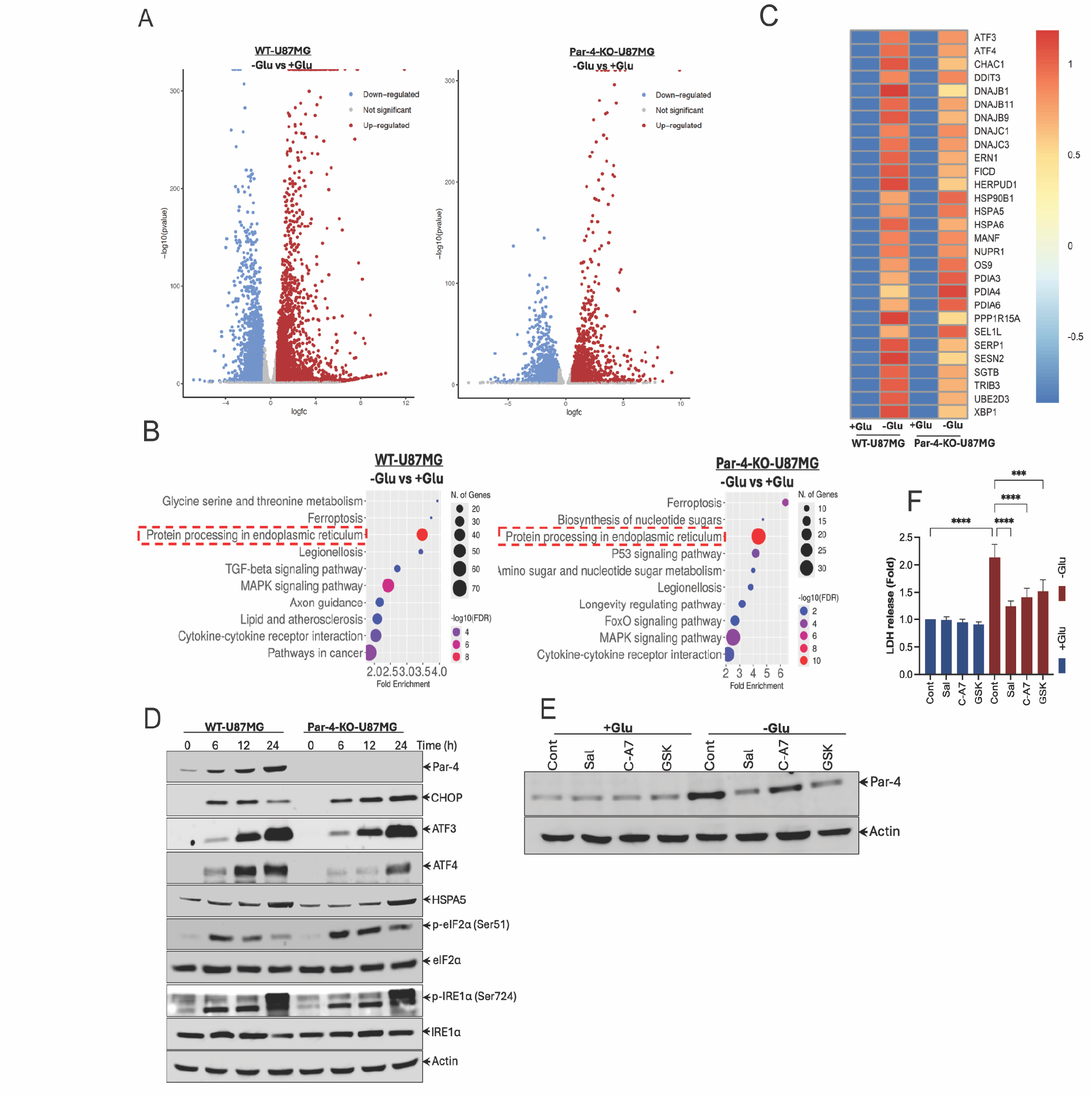
Genome-wide transcriptomic analysis links ER stress to metabolic stress-induced Par-4 activation. (A) Volcano plots showing gene expression changes induced by glucose starvation in WT-U87MG and Par-4-KO-U87MG cells. Significantly up- and downregulated genes are highlighted. (B) KEGG pathway enrichment analysis of genes upregulated by glucose starvation in WT and Par-4-KO cells; top enriched pathways are plotted (fold enrichment and FDR shown). (C) Heatmap of differentially expressed ER stress/UPR-associated genes (normalized expression across samples). The color scale indicates log2 fold change as shown. (D) WT and Par-4-KO-U87MG cells were starved for the indicated times; whole-cell lysates were analyzed by WB for ER stress markers. (E and F) U87MG cells were subjected to glucose starvation in the presence or absence of ER stress inhibitors. (E) Par-4 expression by WB and (F) LDH release expressed as fold vs +Glu. Data mean ± SD (n = 3). ***p < 0.001; ****p < 0.0001.

Consistent with the KEGG findings, GO enrichment analysis also identified ER stress-related biological processes, molecular functions, and cellular components as the most significantly enriched categories in both genotypes (Supplementary Fig. 2). At the gene level, transcripts encoding canonical ER stress mediators-including ATF3, ATF4, CHAC1, DDIT3 (CHOP), HSPA5 (BiP/GRP78), and ERN1 (IRE1α) were markedly upregulated following metabolic stress in both WT and Par-4-KO cells (Fig. 2C). These transcriptomic profiles were corroborated at the protein level, as Western blotting (WB) demonstrated robust induction of ER stress markers, including ATF3, ATF4, CHOP, and HSPA5 (Fig. 2D). In addition, phosphorylation of key ER stress sensors was strongly increased. For instance, phosphorylation of eIF2α at Ser51 and IRE1α at Ser724 was observed in both WT and Par-4-KO cells (Fig. 2D), confirming activation of the PERK and IRE1α branches of the unfolded protein response. Together, these data indicate that metabolic stress elicits a robust ER stress response that may serve as a upstream driver of Par-4 induction. To directly test this model, we employed pharmacological inhibitors targeting distinct arms of the ER stress pathway. Treatment with salubrinal (eIF2α phosphatase inhibitor), GSK2656157 (PERK kinase inhibitor), or Ceapin-A7 (ATF6α pathway inhibitor) significantly attenuated glucose starvation-induced Par-4 expression and the associated cytotoxicity (Fig. 2E and 2F). These results demonstrate that Par-4 induction under metabolic stress is critically dependent on ER stress signaling, establishing a mechanistic link between metabolic stress, unfolded Protein Response (UPR) activation, and Par-4 upregulation.

### Par-4 is a critical mediator of metabolic stress-induced cell death

The preceding data prompted a focused investigation into the functional role of Par-4 in mediating cancer cell susceptibility to metabolic stress. To elucidate its contribution to metabolic stress-induced cell death, we employed a range of genetic loss-of-function models, including CRISPR/Cas9-generated Par-4 knockout U87MG cells (Par-4-KO-U87MG), shRNA-mediated Par-4 knockdown Caco-2 cells (shPar-4 Caco-2), and Par-4 wild-type and knockout mouse embryonic fibroblasts (Par-4^+/+^ and Par-4^-/-^ MEF cells). Across all models, loss of Par-4 consistently attenuated ATP depletion in response to metabolic stress (Fig. 3A), suggesting a direct role for Par-4 in energy crisis-associated cytotoxicity. Importantly, Par-4 deficiency did not alter cell cycle distribution (Fig. 3B), but significantly protected cells from cell death triggered by metabolic stress, as evidenced by reduced LDH release and PI staining (Fig. 3C-D). Par-4-deficient cells also demonstrated enhanced survival under glucose starvation, as reflected by increased colony size and number in crystal violet assays (Fig. 3E), and in live cell imaging (Supplementary Fig. 3). Restoration of wild-type Par-4 in Par-4-KO-U87MG cells fully re-sensitized them to metabolic stress-induced cell death (Fig. 3F-G), confirming the essential and cell-autonomous function of Par-4 in mediating this phenotype. Moreover, ectopic expression of Par-4 in parental U87MG cells further enhanced their susceptibility to metabolic stress (Fig. 3H-I), indicating that Par-4 levels positively correlate with metabolic stress-induced cytotoxicity. To test whether Par-4 overexpression is sufficient to confer metabolic stress sensitivity in otherwise resistant cells, we transfected DDK-tagged Par-4 into MCF-7 cells, which was previously shown to be refractory to metabolic stress-induced death (Fig. 1J-K). Strikingly, enforced Par-4 expression markedly sensitized MCF-7 cells to glucose starvation, as evidenced by ATP depletion and robust increases in LDH release under glucose-deprived conditions (Fig. 3J-L). Consistent with its pro-apoptotic function, Par-4 expression under glucose-replete conditions induced apoptosis, as reflected by the appearance of cleaved PARP (Fig. 3J). In contrast, Par-4 expression alone did not trigger apoptosis when glucose was absent; rather, it significantly potentiated metabolic stress-induced cell death without independently inducing PARP cleavage (Fig. 3J-L). Collectively, these findings establish Par-4 as a master regulator of metabolic stress-induced cytotoxicity, with potential implications for exploiting metabolic vulnerabilities in cancer therapy.

**Fig. 3:**
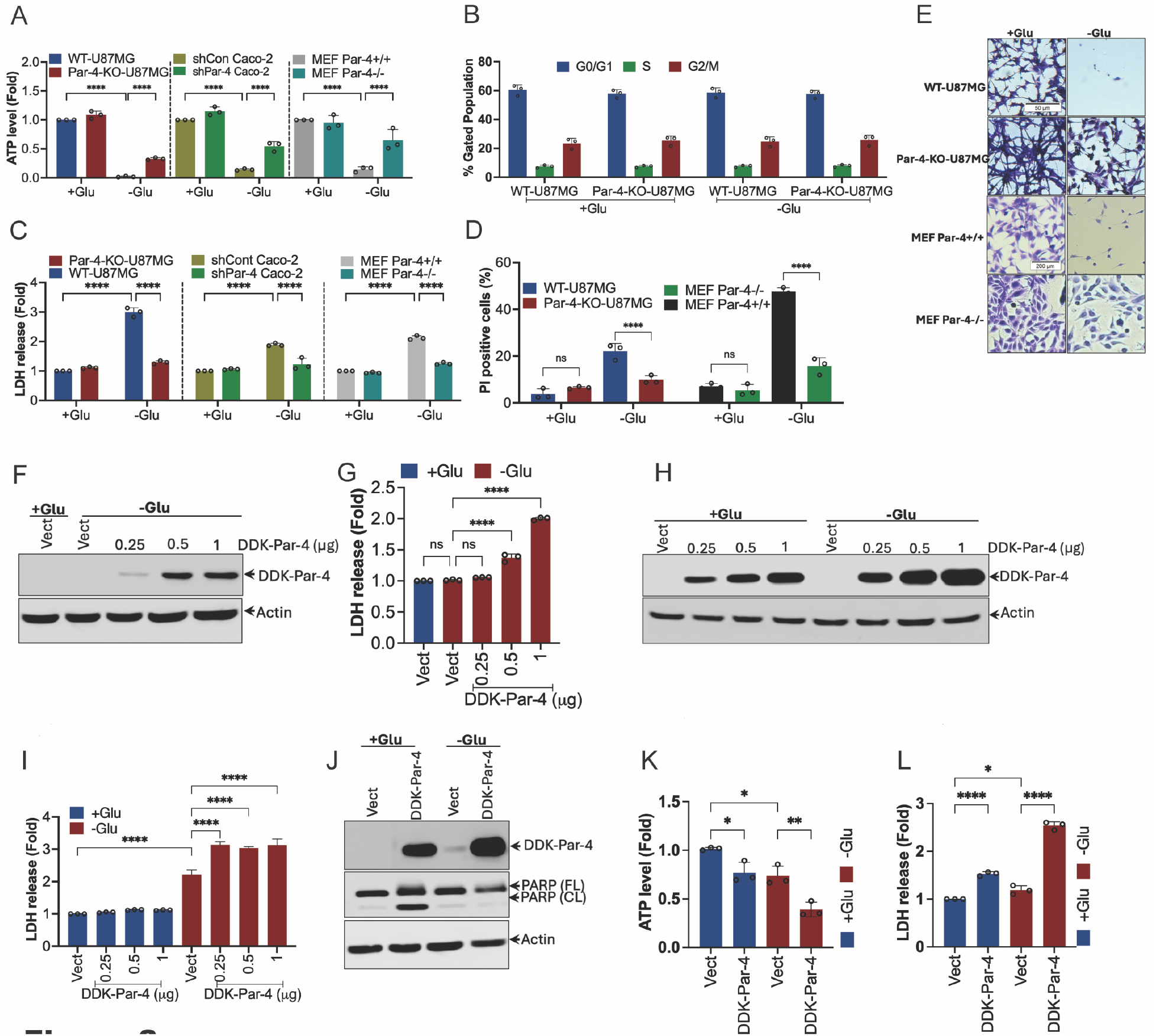
Par-4 is a critical mediator of metabolic stress-induced cell death. (A) Intracellular ATP was measured in U87MG (WT and Par-4-KO), Caco-2 (shCont and shPar-4), and MEFs (Par-4^+/+^ and Par-4^-/-^) after 24 h glucose starvation. Data are mean ± SD (n = 3). ****p < 0.0001. (B) Cell-cycle profiles of WT and Par-4-KO-U87MG following glucose starvation were obtained by PI staining and flow cytometry; representative histograms shown. (C) LDH release in the indicated cell lines after glucose starvation; values plotted as fold change vs +Glu. Mean ± SD (n = 3). ****p < 0.0001. (D and E) Representative (D) PI flow cytometry and (E) crystal violet staining images for indicated cell lines under +Glu and -Glu. (F and G) Par-4-KO-U87MG were transfected with increasing amounts of DDK-Par-4 then subjected to glucose starvation. (F) WB for indicated proteins and (G) LDH release was measured. Data mean ± SD (n = 3). ns = not significant; ****p < 0.0001. (H and I) WT-U87MG were transfected with increasing amount of DDK-Par-4 and subjected to glucose starvation. (H) WB of indicated proteins. (I) Cytotoxicity by LDH release expressed as fold vs +Glu. Mean ± SD (n = 3). ****p < 0.0001. (J-L) MCF-7 cells transfected with DDK-Par-4 and subjected to glucose starvation. (J) WB analysis of indicated proteins, (K) Intracellular ATP levels, and (L) LDH release was measured. Data mean ± SD (n = 3). *p < 0.05; **p < 0.01; ****p < 0.0001.

### Par-4 orchestrates necroptotic and autophagic responses to metabolic stress

To define the mechanisms underlying metabolic stress-induced cell death and identify the RCD programs involved, we treated cells with inhibitors of major RCD pathways. Inhibition of apoptosis with z-VAD-fmk or ferroptosis with ferrostatin-1 (Fer-1) failed to rescue cell viability under metabolic stress, although both agents effectively blocked death induced by their respective positive controls (Fig. 4A-D). By contrast, blockade of autophagy with spautin-1 (SPA), autophinib (AUT), or bafilomycin A1 (BAF) significantly attenuated metabolic stress-induced cell death, indicating that autophagy functions in a pro-death capacity under metabolic stress (Fig. 4B and Supplementary Fig. 4A-D). In addition, pharmacological inhibition of necroptosis using necrostatin-1 (Nec-1; RIPK1 inhibitor) and GSK-872 (RIPK3 inhibitor) robustly suppressed metabolic stress-induced cell death (Fig. 4C and Supplementary Fig. 4C), implicating the canonical RIPK1-RIPK3-MLKL necroptotic axis in metabolic stress-induced cell death.

**Fig. 4:**
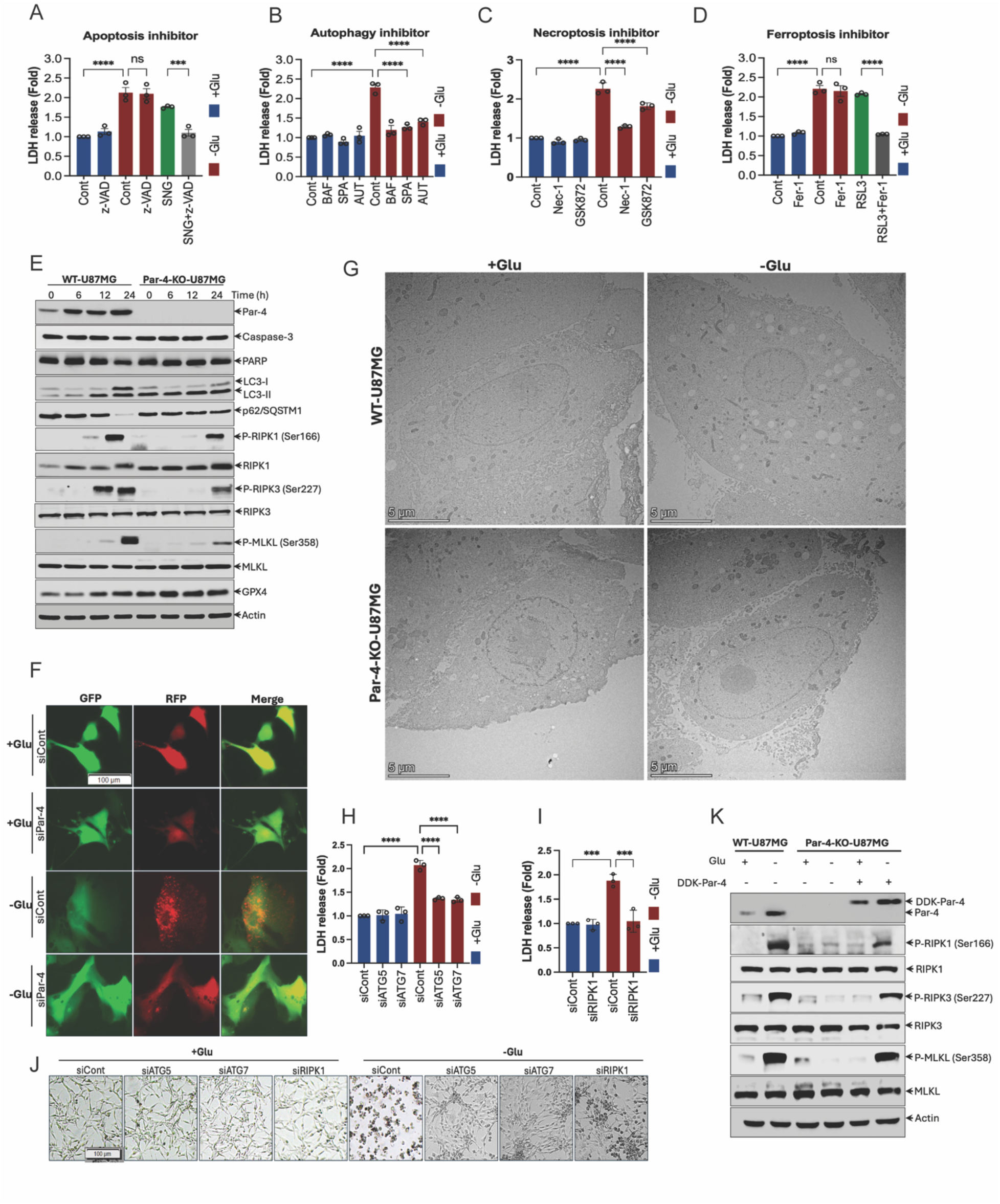
Par-4 regulates necroptotic and autophagic pathways under metabolic stress. (A-D) U87MG cells were subjected to glucose starvation and treated with pathway inhibitors as indicated. (A) apoptosis inhibitor z-VAD-fmK (z-VAD) (SNG used as positive apoptosis control); (B) autophagy inhibitors BAF, SPA, and AUT; (C) necroptosis inhibitors Nec-1 and GSK872; (D) ferroptosis inhibitor Fer-1 (RSL3 used as ferroptosis positive control). Cytotoxicity was quantified by LDH release and expressed as fold vs +Glu. Data mean ± SD (n = 3). ns = not significant; ***p < 0.001; ****p < 0.0001. (E) WT and Par-4-KO-U87MG were subjected to glucose starvation for the indicated times. WB analysis of the indicated proteins. (F) ptf-LC3-expressing U87MG cells were transfected with control or Par-4 siRNA and starved for 8 h; representative fluorescent images captured at ×20 magnification. (G) TEM images of WT and Par-4-KO-U87MG after 12 h glucose starvation showing autophagic structures and cytoplasmic changes. (H and I) U87MG transfected with (H) siCont, siAtg5, and siAtg7 (I) siCont, and siRIPK1 were glucose starved and LDH release measured. Data mean ± SD (n = 3). ***p < 0.001; ****p < 0.0001. (J) Representative phase-contrast images of indicated siRNAs-transfected cells after glucose starvation. (K) WT (untransfected) and Par-4-KO-U87MG reconstituted with DDK-Par-4 were glucose starved. WB analysis of necroptosis markers.

Western blot analysis corroborated these pharmacological studies. Glucose starvation failed to induce apoptotic cleavage of caspase-3 or PARP, or ferroptotic degradation of GPX4 (Fig. 4E and Supplementary Fig. 4E). Instead, phosphorylation of RIPK1, RIPK3, and MLKL, hallmarks of necroptosis was observed, along with LC3-II accumulation and p62/SQSTM1 degradation, consistent with active autophagic flux (Fig. 4E and Supplementary Fig. 4E). Notably, both autophagic and necroptotic signaling were markedly impaired in Par-4 KO cells, highlighting a central role for Par-4 in orchestrating these pathways (Fig. 4E and Supplementary Fig. 4E). To determine how Par-4 regulates autophagic flux during glucose starvation, we monitored LC3 dynamics using the tandem mRFP-GFP-LC3 (ptfLC3) reporter. WT-U87MG cells showed robust accumulation of LC3-positive puncta, including abundant red-only (RFP+/GFP-) autolysosomes and yellow (RFP+/GFP+) autophagosomes, indicative of strong autophagic induction with impaired flux under metabolic stress (Fig. 4F). By contrast, Par-4 KO cells exhibited markedly fewer LC3 puncta, with LC3 remaining largely diffuse and only sparse RFP-only structures, consistent with reduced autophagic burden and preserved autophagic progression.

Transmission electron microscopy revealed distinct ultrastructural differences between WT-U87MG and Par-4-KO-U87MG cells under glucose starvation. (Fig. 4G) WT-U87MG cells exhibited extensive cytoplasmic vacuolization with numerous membrane-bound vesicular structures, accompanied by swollen mitochondria with disrupted, cristae and widespread cytoplasmic disorganization (Fig. 4G). Despite these changes, there was no evidence of chromatin condensation or nuclear fragmentation (Fig. 4G). In contrast, Par-4-KO-U87MG displayed markedly reduced cytoplasmic vacuolization, preservation of mitochondrial structure, and maintenance of overall cellular organization (Fig. 4G). Together, the ptfLC3 reporter assay and confirmatory TEM analysis indicate that Par-4 promotes excessive autophagy activity, leading to vacuolar overload, mitochondrial damage, severe cytoplasmic disruption, and lytic cell death morphology in response to glucose starvation. Supporting this, RNA-seq profiling revealed significant downregulation of autophagy- and necroptosis-associated transcripts in Par-4 KO cells (Supplementary Fig. 4F). Functional silencing of ATG5, ATG7, or RIPK1 by siRNA conferred resistance to metabolic stress-induced cell death, further confirming the requirement of both pathways (Fig. 4H-J, Supplementary Fig. 4G-H). Importantly, ectopic re-expression of Par-4 in Par-4 KO cells restored necroptotic signaling and cell death (Fig. 4K, 3F-G), reinforcing Par-4 as a driver of necroptotic responses. To exclude contributions from other RCD modalities, we applied inhibitors of pyroptosis (Ac-FLTD-CMK), parthanatos (3-aminobenzamide; 3-AB), and entosis (Y-27632), none of which altered metabolic stress-induced cytotoxicity. We also examined the role of calcium signaling, a known modulator of metabolic stress responses. [11] Blockade of calcium influx with cilnidipine or nifedipine significantly reduced cell death, whereas intracellular calcium chelation with EGTA or BAPTA-AM was ineffective (Supplementary Fig. 4I), suggesting that extracellular calcium entry rather than cytosolic accumulation is critical. Collectively, these results establish Par-4 as a master regulator of metabolic stress-induced cell death by coordinating autophagy and necroptosis. This positions Par-4 as a pivotal node in the metabolic stress response network.

### Par-4 activates NRF-2 signaling and drives necroptosis under metabolic stress

Since our findings consistently indicate that Par-4 is the key driver of necroptosis under metabolic stress, we next explored whether Par-4-dependent necroptosis involves NRF2-mediated transcriptional reprogramming. Genome-wide transcriptomic analysis revealed that several canonical or noncanonical NRF2 target genes were markedly upregulated in WT-U87MG cells compared to Par-4 KO cells under metabolic stress (Fig. 5A), suggesting that Par-4 may function as a positive regulator of the NRF2 signaling pathway in the context of its pro-necroptotic role. Quantitative real-time PCR analysis confirmed that mRNA levels of canonical NRF2 target genes such as HO-1 and SLC7A11 were significantly elevated in WT-U87MG cells following metabolic stress, whereas their induction was blunted in Par-4 KO cells (Fig. 5B). Notably, NRF2 mRNA expression remained unchanged between the group, however, WB analysis revealed increased protein levels of NRF2, HMOX1, and SLC7A11 in WT cells compared to Par-4-deficient cells (Fig. 5C), indicating that Par-4 promotes NRF2 stabilization or activation at the post-transcriptional level. These results were consistently observed in Caco-2, MEF, and HeLa cells (Supplementary Fig. 5A-C), as well as in U87MG cells following DRB-18-mediated metabolic stress (Fig. 5D). Importantly, pharmacological inhibition of NRF2 using ML385, or genetic silencing via shRNA, led to a marked suppression of HO-1 and SLC7A11 expression, and significantly reduced Par-4-dependent necroptosis following metabolic stress (Fig. 5E-L). Notably, NRF2 inhibition did not affect Par-4 expression levels (Fig. 5E), supporting the model that NRF2 functions downstream of Par-4. Furthermore, ectopic expression of NRF2 in Par-4 KO cells restored NRF2 and SLC7A11 expression and necroptotic features (Fig. 5M-N), reinforcing the notion that Par-4 promotes necroptosis, in part, by activating NRF2-dependent stress-responsive gene expression that facilitates RCD. Together, these data reveal a previously unrecognized pathway whereby Par-4 induces necroptosis under metabolic stress by engaging the NRF2 axis, positioning Par-4 as a central regulator of both redox signaling and RCD.

**Fig. 5:**
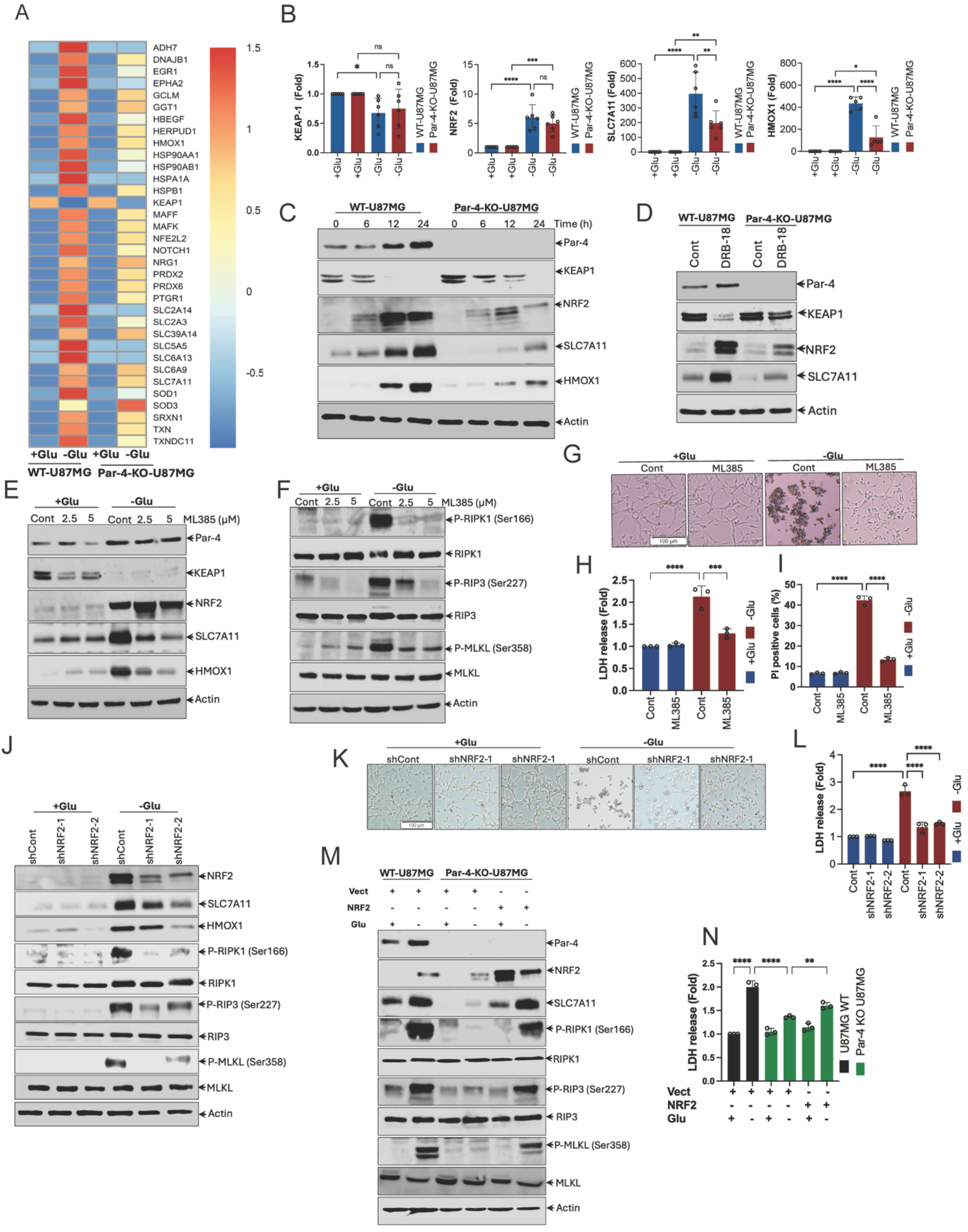
Par-4-NRF2 signaling axis in metabolic stress-induced necroptosis. (A) Heatmap of NRF2-regulated genes (RNA-seq) comparing WT and Par-4-KO-U87MG cells in the presence or absence of glucose; normalized expression values shown. (B) qRT-PCR quantification of KEAP1, NRF2, SLC7A11, HMOX1 mRNA in WT and Par-4-KO cells under +Glu or -Glu. Data are mean ± SD (n = 6). ns = not significant; *p < 0.05; **p < 0.01; ***p < 0.001; ****p < 0.0001. (C and D) WB analysis of indicated proteins in WT and Par-4-KO-U87MG following (C) glucose starvation for indicated time points and (D) treatment with DRB-18. (E-I) WT-U87MG treated with the indicated concentrations of ML385 under +Glu or -Glu. (E) NRF2 pathway by WB, (F) necroptosis markers by WB, (G) representative phase-contrast images, (H) LDH release, and (I) PI staining and flow cytometry. Data are mean ± SD (n = 3). ***p < 0.001; ****p < 0.0001. (J-L) U87MG cells transduced with control or shNRF2 (shNRF2-1 and shNRF2-2) were glucose starved. (J) WB analysis of indicated proteins, (K) representative phase-contrast images, and (L) LDH release was analysed. Data are mean ± SD (n = 3). ****p < 0.0001. (M and N) WT-U87MG cells (untransfected) and Par-4-KO-U87MG cells transfected with FLAG-NRF2 were cultured in the presence or absence of glucose. Following glucose starvation, (M) indicated proteins were analyzed by WB and (N) LDH release was measured. Data are shown as mean ± SD (n = 3). **p < 0.01; ****p < 0.0001.

### Par-4 promotes NRF-2-dependent necroptosis via autophagy-mediated KEAP1 degradation under metabolic stress

Given that Par-4 enhanced NRF2 protein accumulation without affecting NRF2 mRNA levels, we next sought to define the post-translational mechanism underlying Par-4-mediated NRF2 activation during metabolic stress. We therefore investigated whether Par-4 regulates the stability of KEAP1, a substrate adaptor for the Cullin3 ubiquitin ligase complex that targets NRF2 for ubiquitination and proteasomal degradation under basal conditions. We first examined KEAP1 protein dynamics in response to glucose starvation in WT and Par-4-KO-U87MG cells. Under glucose starvation, KEAP1 protein levels progressively declined in WT cells whereas this reduction was markedly attenuated in Par-4 KO cells (Fig. 5C-D, Supplementary Fig. 5A-B), indicating defective KEAP1 degradation in the absence of Par-4. KEAP1 mRNA levels were unaffected by glucose starvation or Par-4 status (Fig. 5B), suggesting that Par-4 regulates KEAP1 through a post-transcriptional mechanism. Consistently, ectopic expression of Par-4 accelerated KEAP1 loss and concomitantly enhanced NRF2 accumulation and activation of its downstream target SLC7A11 during glucose starvation (Fig. 6A-B), indicating that Par-4 actively promotes KEAP1 turnover to enable NRF2 signaling under metabolic stress. To directly assess KEAP1 protein stability, we performed cycloheximide (CHX) chase assays. In WT cells, CHX treatment resulted in rapid KEAP1 degradation, with an estimated half-life of approximately 6 hours. In contrast, KEAP1 remained stable for more than 12 hours in Par-4 KO cells (Fig. 6C and Supplementary Fig. 6A), demonstrating that Par-4 is required for efficient KEAP1 turnover. KEAP1 degradation has been reported to occur via both proteasomal and autophagy-dependent pathways. To determine the dominant route, CHX-treated cells were exposed to the proteasome inhibitor MG132 or the late-stage autophagy inhibitor BAF. MG132 failed to restore KEAP1 levels, whereas BAF robustly blocked KEAP1 degradation (Fig. 6D-E), indicating that KEAP1 turnover is primarily mediated through autophagy rather than the proteasome in this context. To further substantiate the requirement for autophagy, we employed multiple pharmacological autophagy inhibitors during glucose starvation. Inhibition of early-stage autophagy using SPA or AUT, as well as late-stage inhibition with BAF, consistently prevented KEAP1 degradation (Fig. 6F-G, and Supplementary Fig. 6B). Autophagy inhibition not only stabilized KEAP1 but also suppressed NRF2 protein accumulation, reduced expression of its transcriptional target SLC7A11, and attenuated necroptotic cell death (Fig. 6F-I and Supplementary Fig. 6C), demonstrating that autophagy is essential for Par-4-mediated NRF2 activation and downstream cell fate regulation. To genetically define the autophagic machinery involved, we silenced ATG5 and ATG7, core components required for canonical autophagosome formation. Knockdown of either gene impaired LC3-II accumulation and p62 turnover, blocked KEAP1 degradation, and significantly reduced necroptotic responses under glucose starvation (Fig. 6J-K). These results establish that canonical ATG5/ATG7-dependent autophagy is required for Par-4-driven KEAP1 degradation. Given that p62/SQSTM1 serves as a selective autophagy receptor linking ubiquitinated cargo to the autophagic machinery, we next examined its role in KEAP1 turnover. DsRed-tagged KEAP1 was overexpressed in WT and Par-4-KO-U87MG cells, followed by glucose starvation and immunoprecipitation using anti-DsRed antibody. Under nutrient-deprived conditions, both KEAP1 and p62/SQSTM1 signals were markedly reduced in DsRed-KEAP1 immunoprecipitates from WT cells, whereas Par-4 KO cells retained higher levels of both proteins (Fig. 6L), indicating differential regulation of KEAP1-p62/SQSTM1 complexes. The concurrent loss of KEAP1 and p62/SQSTM1 in WT cells suggests co-degradation, consistent with p62/SQSTM1 acting as a selective autophagy adaptor and substrate during KEAP1 turnover. In contrast, persistence of both proteins in Par-4 KO cells indicates impaired autophagy-dependent clearance. Consistently, siRNA-mediated depletion of p62 significantly attenuated glucose starvation-induced KEAP1 degradation (Fig. 6M), confirming an essential role for p62/SQSTM1 in this process. Together, these findings identify Par-4-directed autophagic degradation of KEAP1 (KEAPophagy) as a key post-translational mechanism regulating KEAP1 stability, thereby enabling NRF2 activation and driving necroptotic cell death under metabolic stress.

**Fig. 6:**
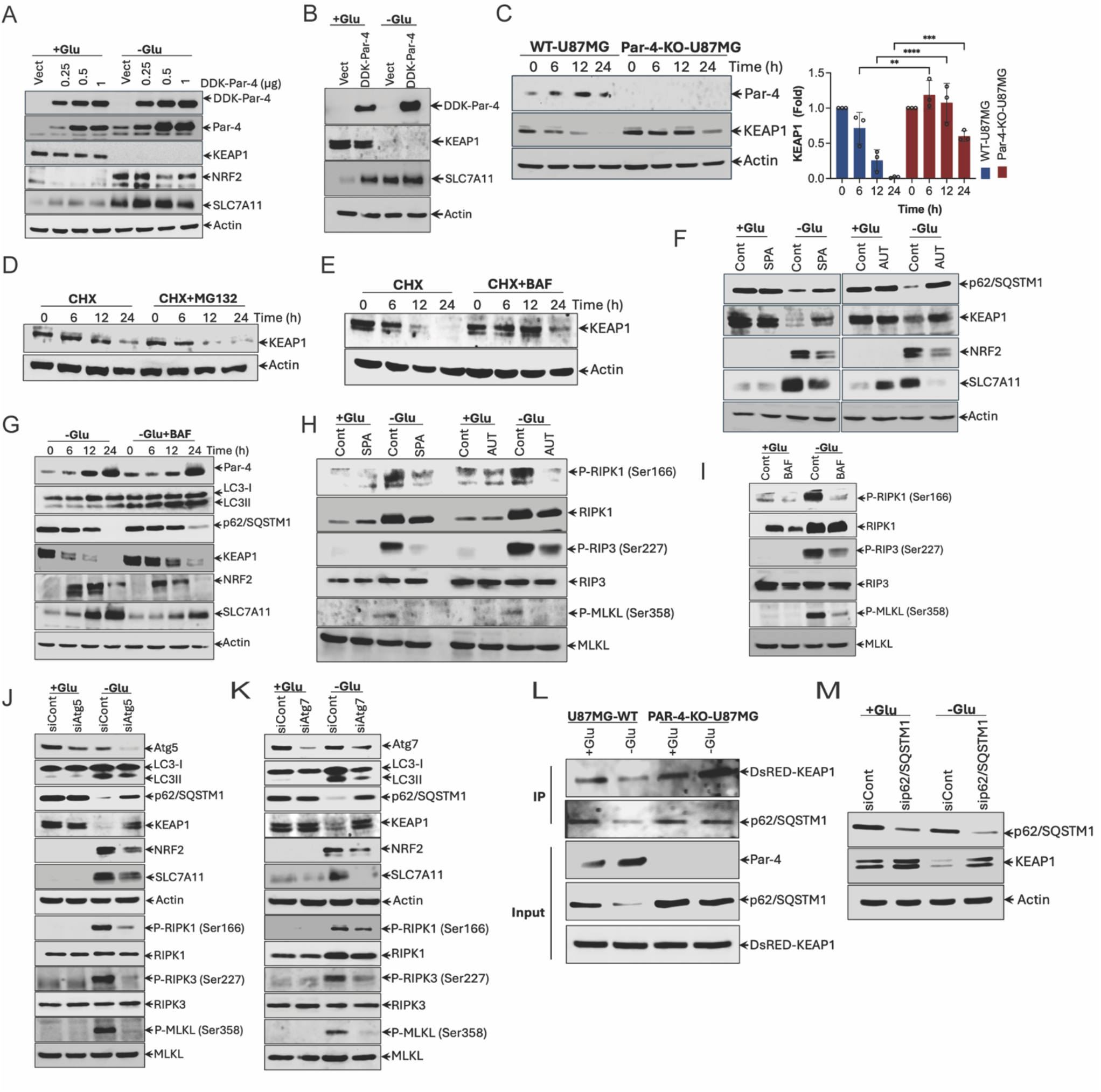
Par-4 promotes autophagy-dependent degradation of KEAP1 to modulate NRF2 signaling and necroptosis during metabolic stress. (A) WT-U87MG cells were transfected with increasing amounts of DDK-Par-4 and cultured in the presence or absence of glucose. The indicated proteins were analyzed by WB. (B) MCF-7 cells were transfected with DDK-Par-4 and cultured in the presence or absence of glucose. The indicated proteins were analyzed by WB. (C) WT and Par-4-KO-U87MG treated with CHX for indicated times; KEAP1 levels assessed by WB and quantified relative to actin. Data mean ± SD (n = 3). **p < 0.01; ***p < 0.001; ****p < 0.0001. (D and E) WT-U87MG cells treated with CHX with or without (D) MG132 or (E) BAF. Stability of KEAP1 was assessed by WB. (F) WT-U87MG cells were treated with SPA or AUT under +Glu or -Glu conditions and subjected to WB analysis for the indicated proteins (G) WT-U87MG cells were cultured in glucose-free medium in the presence or absence of BAF. Autophagy markers (LC3-I/II and p62/SQSTM1) and NRF2 pathway components were analyzed by WB. (H and I) WT-U87MG treated with (H) SPA or AUT or (I) BAF in the presence or absence of glucose. WB for necroptosis markers. (J and K) WT-U87MG cells were transfected with control siRNA or siRNAs targeting (J) Atg5 or (K) Atg7 and cultured under +Glu or -Glu conditions; WB for autophagy, NRF2, and necroptosis markers. (L) WT and Par-4-KO-U87MG expressing DsRED-KEAP1 were glucose starved; KEAP1 complexes were immunoprecipitated and probed for p62/SQSTM1. Input lysates are shown. (M) WT-U87MG cells were transfected with control or p62/SQSTM1 siRNA and cultured under +Glu or -Glu conditions. The indicated proteins were analyzed by WB.

### Disulfidptosis acts as a proximal trigger for Par-4-dependent necroptosis under metabolic stress

Recent work from Boyi Gan’s group identified disulfidptosis, a RCD modality driven by excessive disulfide bond formation in actin cytoskeletal proteins during glucose starvation and dependent on SLC7A11-mediated cystine uptake. [14] Given our findings that Par-4 regulates SLC7A11 expression and is required for necroptosis under metabolic stress, we hypothesized that Par-4-dependent necroptosis mechanistically converges on, and is executed downstream of disulfidptosis.

To test this model, we first assessed cytoskeletal disulfide accumulation using non-reducing SDS-PAGE, a defining biochemical hallmark of disulfidptosis. Under glucose starvation, cytoskeletal proteins exhibited reduced electrophoretic mobility and high-molecular-weight smearing, indicative of extensive disulfide cross-linking. After 12 hr of glucose starvation, we observed pronounced disulfide-dependent smearing of FLNA, FLNB, myosin IIa, and drebrin in U87MG and Caco-2 cells (Fig. 7A and Supplementary Fig. 7A). Strikingly, this phenotype was markedly suppressed in Par-4-deficient cells, establishing Par-4 as an essential upstream regulator of disulfidptosis.

**Fig. 7:**
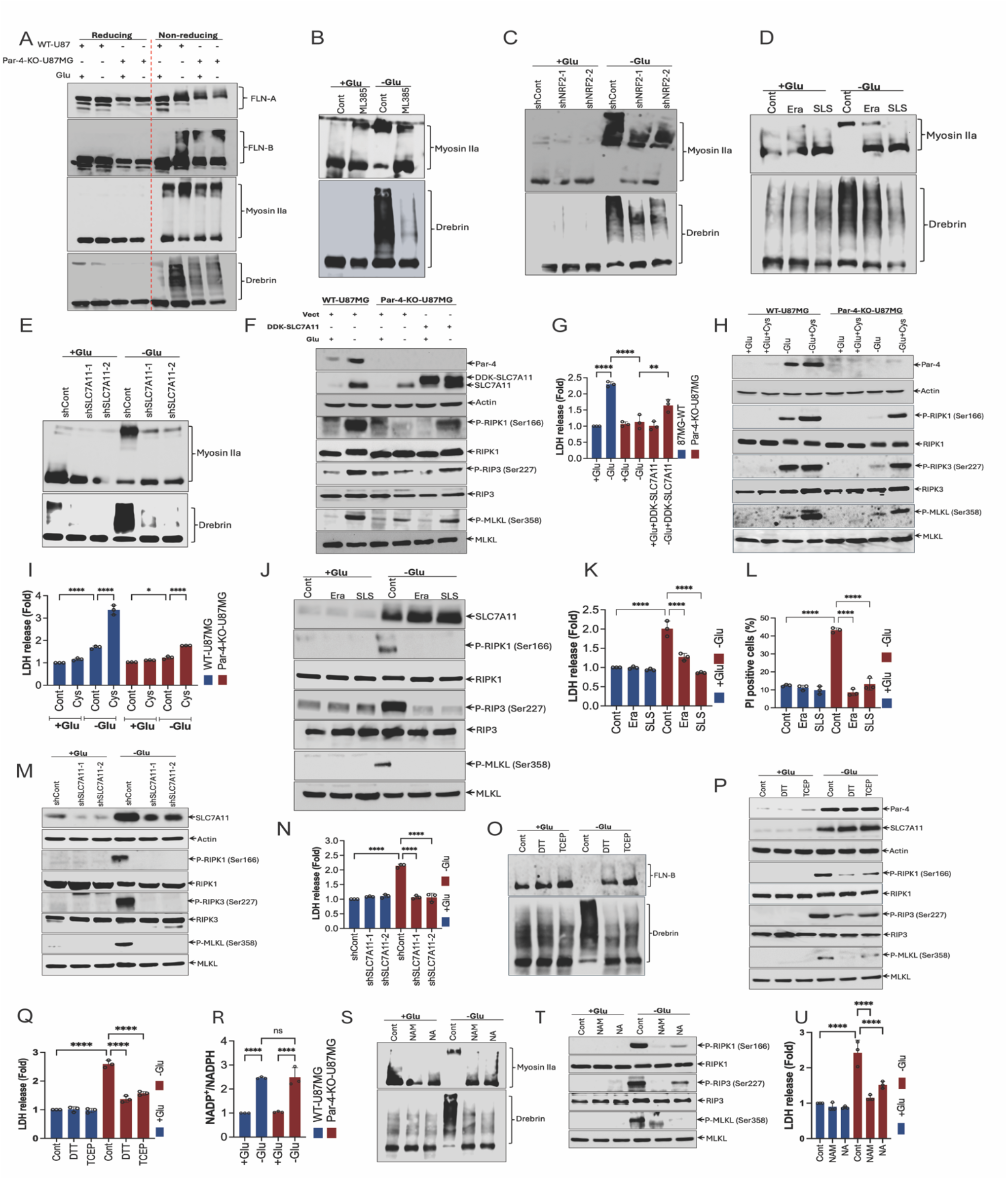
Disulfidptosis initiates Par-4-dependent necroptosis during metabolic stress. (A) WT and Par-4-KO-U87MG cells were cultured in the presence or absence of glucose; cytoskeletal proteins analyzed by WB under non-reducing or reducing conditions. (B-E) U87MG cells were cultured in the presence or absence of glucose and treated with (B), ML385, (C) shNRF2 (shNRF2-1 and shNRF2-2), (D) Era or SLS, and (E) shSLC7A11 (shSLC7A11-1, shSLC7A11-2) as indicated. Cytoskeletal proteins were analyzed by WB under non-reducing conditions. (F and G) WT-U87MG cells (untransfected) and Par-4-KO-U87MG cells transfected with DDK-SLC7A11 were cultured in the presence or absence of glucose. (F) Necroptosis signaling by WB and (G) LDH release was measured. Data are shown as mean ± SD (n = 3). **p < 0.01; ****p < 0.0001. (H and I) WT and Par-4-KO-U87MG treated with cystine (Cys) in the presence or absence of glucose. (H) Necroptosis signaling by WB and (I) LDH release was measured. Data are mean ± SD (n = 3). *p < 0.05; ****p < 0.0001. (J-L) U87MG cells treated with Era or SLS in the presence or absence of glucose. (J) Necroptosis signaling by WB, (K) LDH release, and (L) PI staining and flow cytometry was carried out. Data are mean ± SD (n = 3). ****p < 0.0001. (M and N) U87MG transduced with control or shSLC7A11 were cultured in the presence or absence of glucose. (M) Necroptosis signaling by WB and (N) LDH release was performed. Data are mean ± SD (n = 3). ****p < 0.0001. (O-Q) U87MG treated with DTT or TCEP in the presence or absence of glucose. (O) Cytoskeletal proteins were analyzed by WB under non-reducing conditions, (P) necroptosis signaling by WB, and (Q) LDH release was carried out. Data are mean ± SD (n = 3). ****p < 0.0001. (R) NADP^+^/NADPH ratios measured enzymatically in WT and Par-4-KO-U87MG cells in the presence or absence of glucose. Data are mean ± SD (n = 3). ns; ****p < 0.0001. (S-U) WT-U87MG treated with NAM or NA in the presence or absence of glucose. (S) Cytoskeletal proteins were analyzed by WB under non-reducing conditions, (T) necroptosis signaling by WB, and (U) LDH release. Data are mean ± SD (n = 3). ****p < 0.0001.

Consistent with this conclusion, pharmacological inhibition or genetic silencing of NRF2 or SLC7A11 phenocopied Par-4 loss and robustly attenuated cytoskeletal disulfide accumulation during glucose starvation (Fig. 7B-E), defining a Par-4-NRF2-SLC7A11 axis that controls disulfidptotic stress. We next asked whether necroptosis arises downstream of this disulfide-driven cytoskeletal collapse. Notably, ectopic expression of SLC7A11 or supplementation with excess extracellular cystine fully restored glucose starvation-induced necroptosis in Par-4 knockout cells (Fig. 7F-I). Additionally, pharmacological inhibition of SLC7A11 with erastin or sulfasalazine, or shRNA-mediated SLC7A11 knockdown, abolished necroptotic cell death despite intact Par-4 signaling (Fig. 7J-N, Supplementary Fig. 7B-C). These data place SLC7A11-dependent disulfidptosis upstream of necroptosis execution.

Importantly, treatment with the reducing agents DTT or TCEP suppressed both cytoskeletal disulfide accumulation and necroptosis without affecting Par-4 expression or activation (Fig. 7O-Q), demonstrating that disulfide stress is a functional intermediate rather than a secondary byproduct of cell death. Mechanistically, glucose starvation impaired PPP flux, leading to profound NADPH depletion and accumulation of intracellular cystine. Because cystine reduction to cysteine is highly dependent on NADPH availability, elevated SLC7A11 expression under these conditions exacerbates disulfide stress. [14] Accordingly, glucose starvation markedly increased the NADP^+^/NADPH ratio (Fig. 7R).

Finally, we examined whether NAD^+^ metabolism modulates this pathway. Nicotinamide (NAM) and nicotinic acid (NA), precursors for NAD^+^ biosynthesis that support cellular redox balance and NADPH regeneration, significantly suppressed both disulfidptosis and necroptosis during glucose starvation (Fig. 7S-U, Supplementary Fig. 7D-E). Together, these findings define a hierarchical model in which glucose starvation-induced NADPH depletion enables Par-4-dependent SLC7A11 upregulation, thereby triggering disulfidptosis that is required for necroptosis execution.

## Discussion

Metabolic stress, particularly glucose starvation, imposes a severe challenge to tumor cells by disrupting bioenergetic homeostasis and activating RCD pathways. [8–11, 38] Par-4 is a well-established tumor suppressor that can trigger apoptosis, [39] and other non-apoptotic cell death programs [19] in response to diverse stresses; however, its contribution to metabolic stress responses has remained poorly defined. The present study identifies that Par-4 as a glucose-sensing pro-death effector that repurposes classically cytoprotective pathways including ER stress signaling pathway, [40] autophagy [12, 41] and the KEAP1-NRF2-SLC7A11 axis [42] into a coordinated disulfidptosis-linked necroptotic program during metabolic stress. Disulfidptosis is increasingly recognized as a RCD modality triggered by cystine-driven disulfide stress and actin cytoskeleton collapse in SLC7A11high cells. [14, 43, 44]

Metabolic stress-induced Par-4 expression was tightly coupled to ATP depletion and cell death across multiple cancer cell types, but not in non-transformed or intrinsically resistant cells, indicating that Par-4 specifically marks metabolically vulnerable tumors. The fact that inhibition of glycolysis or glucose transport phenocopied glucose starvation, whereas transient glucose replenishment or supplementation with downstream glycolytic intermediates rapidly suppressed Par-4 expression and restored viability, indicates that Par-4 is acutely responsive to intracellular energy status and glycolytic flux rather than to glucose availability. This is consistent with emerging concepts that cancer cells exhibit “glucose addiction” and rely on glycolysis and the PPP to sustain ATP and NADPH pools. [45] In this context, Par-4 functions as a metabolic checkpoint, with its induction signals that energetic compromise is no longer compatible with survival and triggers engagement of downstream cell death programs.

Autophagy, apoptosis, and necroptosis are three major stress-responsive programs that determine cellular fate. Extensive crosstalk between autophagy and apoptosis has been delineated, whereas the relationship between autophagy and necroptosis is only beginning to emerge and remains mechanistically incompletely defined at the mechanistic level. [17, 46–48] Within this conceptual framework, the present study reveals that Par-4 occupies a central position at the interface of these pathways by controlling a dual necroptotic and autophagy-dependent death response, extending its well-established role as a cancer-selective inducer of apoptosis. [19, 39] While pharmacologic blockade of apoptosis or ferroptosis failed to rescue viability, inhibition of autophagy or necroptosis substantially reduced cell death during glucose starvation, and genetic ablation of Par-4 suppressed both LC3-II flux and phosphorylation of RIPK1, RIPK3, and MLKL. These findings indicate that Par-4 is required for full engagement of the canonical necroptotic machinery as well as for pathological amplification of autophagy, consistent with recent reports that Par-4 can drive autophagy-mediated cell death and autophagy-dependent ferroptosis in cancer cells. [29, 30] Autophagy and necroptosis are beginning to be recognized as interconnected processes, with excessive or stalled autophagy capable of promoting lytic cell death and necroptotic signaling. [13, 49] Here, Par-4 appears to coordinate this crosstalk, transforming an initially adaptive autophagic response into a destructive program that cooperates with RIPK1-RIPK3-MLKL activation to enforce metabolic stress-induced cytotoxicity. Together with our earlier work showing that Par-4 can simultaneously trigger apoptosis and autophagic cell death, and can induce p53-dependent senescence in glioma and other cell types, [19, 28, 31, 39, 50] these findings support a broader view of Par-4 as a pleiotropic tumor suppressor that integrates apoptosis, autophagy, ferroptosis, senescence, and now necroptotic outputs to eliminate stressed cancer cells. [19, 30]

A central mechanistic insight from this study is that Par-4 promotes necroptosis by reprogramming the KEAP1-NRF2-SLC7A11 axis, a pathway classically associated with tumor survival. [42, 51, 52] Under glucose starvation, Par-4-proficient cells exhibit robust induction of the NRF2 target genes HO-1 and SLC7A11, whereas Par-4-deficient cells show a markedly attenuated response despite comparable NRF2 mRNA levels. Pharmacologic or genetic inhibition of NRF2 suppresses HO-1 and SLC7A11 expression and attenuates necroptosis without affecting Par-4, while enforced NRF2 expression restores necroptotic death in Par-4-null cells. These findings place NRF2 downstream of Par-4 and demonstrate that Par-4 repurposes NRF2-dependent stress transcription to promote, rather than prevent, cell death.

Mechanistically, this Par-4-NRF2 coupling is mediated by KEAPophagy, the selective autophagic degradation of KEAP1. KEAP1 normally functions as a CUL3 adaptor that targets NRF2 for proteasomal degradation, and its removal via p62/SQSTM1-dependent autophagy is a well-established mechanism of NRF2 activation. [37, 53, 54] Our demonstration that KEAP1 undergoes Par-4-driven, p62/SQSTM1-dependent KEAPophagy under glucose starvation extends prior observations linking KEAP1 degradation to cell death signaling. In hepatocyte lipoapoptosis, autophagic degradation of KEAP1 activates JNK-dependent induction of the BH3-only proteins BIM and PUMA, thereby engaging mitochondrial apoptosis. [55] In contrast, in glucose-starved tumor cells, Par-4-mediated KEAPophagy redirects NRF2 signaling toward SLC7A11 upregulation, driving redox imbalance conditions. This NRF2-SLC7A11-driven redox dysregulation cooperates with metabolic stress to activate the RIPK1-RIPK3-MLKL axis and execute necroptotic cell death. Thus, although KEAP1 degradation represents a shared upstream event across stress contexts, the downstream death outcome, apoptosis versus necroptosis is determined by the metabolic state and KEAPophagy-dependent cellular context.

Disulfidptosis, first described in SLC7A11 high cells, is a RCD pathway driven by excessive disulfide bond formation in actin cytoskeleton proteins when cystine uptake is high and glucose-derived NADPH regeneration is limited. In this setting, actin crosslinking causes cytoskeletal collapse and a form of cell death that is distinct from apoptosis, necroptosis, and ferroptosis. [14, 43, 44, 56] In line with this model, glucose starvation in the current study triggered pronounced disulfide-dependent smearing of FLNA, FLNB, myosin IIa, and drebrin, which was markedly reduced in Par-4-deficient cells and in cells in which NRF2 or SLC7A11 was inhibited, establishing a Par-4-NRF2-SLC7A11 axis as a key driver of disulfidptotic stress. Ectopic SLC7A11 expression or cystine supplementation restored both actin disulfide accumulation and necroptosis in Par-4-knockout cells, whereas pharmacologic or genetic inhibition of SLC7A11 abolished necroptosis despite intact Par-4 signaling, mirroring prior observations that SLC7A11 is indispensable for disulfidptosis initiation. [14] Moreover, reducing agents such as DTT or TCEP abolished actin disulfide crosslinking and the associated necroptosis without affecting Par-4 induction, consistent with prior studies showing that both thiol- or no-thiol-reducing agents reverse actin disulfide adducts and suppress disulfidptotic cell death. [14] These findings demonstrate that disulfide stress functions as a critical intermediate rather than a passive byproduct of cell death. Mechanistically, our data indicate that glucose starvation impaired PPP flux and increased the NADP+/NADPH ratio independently of Par-4, placing NADPH collapse upstream, in agreement with studies showing that restriction of NADPH supply is a key prerequisite for disulfidptosis in SLC7A11 high cells. [14] Within this redox-compromised background, Par-4-driven KEAPophagy stabilizes NRF2, which upregulates SLC7A11 and enhances cystine influx, thereby amplifying disulfide stress and pushing the actin cytoskeleton toward catastrophic crosslinking.

Consistent with a causal role for NADPH-dependent redox buffering, supplementation with the NAD^+^ precursors NAM and NA, which support NADPH regeneration via nucleotide and metabolic recycling pathways, [57] markedly attenuated both disulfidptosis and necroptosis in glucose-starved cells. As disulfidptosis progresses, actin network collapse and loss of membrane-cytoskeleton coupling are expected to lower the mechanical threshold for MLKL-mediated membrane permeabilization and facilitate Ca2+ influx and damage-associated molecular pattern (DAMP) release, creating a microenvironment that favors robust necroptotic execution. [58, 59] The ability of both pharmacological and genetic inhibition of NRF2 and SLC7A11 to rescue canonical RIPK1-RIPK3-MLKL signaling and cell death, as well as the ability of reducing agents and NAD^+^ precursors to protect against RIPK1-RIPK3-MLKL activation and cell death, supports a model in which disulfidptosis functions as a proximal structural and redox trigger that feeds into Par-4-dependent necroptosis.

Collectively, our findings establish Par-4 as a central metabolic stress integrator that converts glucose deprivation into a coordinated cell death program, extending its function beyond classical apoptosis. We identify a Par-4-dependent signaling axis in which p62/SQSTM1-mediated KEAPophagy promotes NRF2 stabilization and SLC7A11-driven cystine uptake under NADPH-limiting conditions, thereby amplifying disulfide stress and triggering necroptotic execution. This autophagy-dependent disulfidptotic-necroptotic pathway defines a previously unrecognized metabolic vulnerability in stressed tumor cells. Targeting Par-4, KEAPophagy, or downstream redox signaling may therefore represent a promising strategy to selectively modulate necroptosis in cancer and other necroptosis-associated pathologies.

## Materials and methods

### Chemical Reagents and Inhibitors

Chemical inhibitors and reagents used in this study included benzyloxycarbonyl-Val-Ala-Asp(OMe)-fluoromethylketone (z-VAD-fmk) (ALX260-020-M005; Enzo Life Sciences), bafilomycin A1 (BAF) (SC-201550; Santa Cruz Biotechnology), Spautin (SPA) (567569; Millipore), Autophinib (AUT) (S8596; Selleck Chemicals), necrostatin-1 (Nec-1) (SC-200142; Santa Cruz Biotechnology), GSK872 (5.30389; Sigma-Aldrich), ferrostatin-1 (Fer-1) (SC-498126; Santa Cruz Biotechnology), SNG (SC-202800; Santa Cruz Biotechnology), Ras-selective lethal 3 (RSL3) (SML2234; Sigma-Aldrich), 3-bromopyruvate (3-BP) (S5426; Selleck Chemicals), DRB18 (S9636; Selleck Chemicals), STF-31 (351801; Sigma-Aldrich), and 2-deoxy-D-glucose (2-DG) (D8375; Sigma-Aldrich). Additional reagents included sodium pyruvate (Sod-Py) (11360070; Gibco), phosphoenolpyruvate (PEP) (10108294001; Roche), salubrinal (SC-202332A; Santa Cruz Biotechnology), GSK2656157 (S7033; Selleck Chemicals), CA-7 (E1099; Selleck Chemicals), acetyl-Phe-Leu-Thr-Asp-chloromethylketone (Ac-FLTD-CMK) (S9817; Selleck Chemicals), 3-aminobenzamide (S1132; Selleck Chemicals), Y-27632 (688000; Sigma-Aldrich), nifedipine (PHR1290; Supelco), cilnidipine (C1493; Sigma-Aldrich), ethylene glycol tetraacetic acid (EGTA) (324626; Millipore), 1,2-bis(o-aminophenoxy)ethane-N,N,N′,N′-tetraacetic acid tetrakis(acetoxymethyl ester) (BAPTA-AM) (S7534; Selleck Chemicals), erastin (E7781; Sigma-Aldrich), sulfasalazine (SLS) (SC-204312; Santa Cruz Biotechnology), ML385 (S8790; Selleck Chemicals), nicotinamide (NAM) (N0636; Sigma-Aldrich), nicotinic acid (NA) (170860; Sigma-Aldrich), MG132 (SC-201270A; Santa Cruz Biotechnology), and cycloheximide (CHX) (C7698; Sigma-Aldrich). Crystal violet (32675; Sigma-Aldrich), dimethyl sulfoxide (DMSO) (5879, D4259; Sigma-Aldrich), phenylmethylsulfonyl fluoride (PMSF) (P7626; Sigma-Aldrich), dithiothreitol (DTT) (D9779; Sigma-Aldrich), tris(2-carboxyethyl)phosphine (TCEP) (Selleck Chemicals, Houston, TX, USA), and D-glucose (G7021; Sigma-Aldrich) were also used as indicated.

### Cell Culture Media and Supplements

Dulbecco’s modified Eagle’s medium (DMEM; 31885-049), glucose-free DMEM (11966025), Opti-MEM (51985-026), McCoy’s 5A medium (36600-021), RPMI 1640 GlutaMAX (Cat# 61870-010), and glucose-free RPMI 1640 (11879020) were purchased from Gibco (Thermo Fisher Scientific, Waltham, MA, USA). Additional supplements included penicillin-streptomycin (10,000 U/mL), phosphate-buffered saline (PBS; 17710-015), trypsin-EDTA (25300-054), fetal bovine serum (FBS; A5256801), and dialyzed FBS (26400044), all from Gibco (Thermo Fisher Scientific, Waltham, MA, USA).

### Transfection and lentiviral reagents

Transient transfections were performed using HiPerFect Transfection Reagent (301705; QIAGEN, Hilden, Germany) or EndoFectin™ Max Transfection Reagent (EF013; GeneCopoeia, Rockville, MD, USA), according to the manufacturers’ instructions. Lentiviral particles were generated using the Lenti-Pac™ HIV Expression Packaging Kit (LT002; GeneCopoeia) and EndoFectin™ Lenti Transfection Reagent (EF001; GeneCopoeia).

### Cell culture conditions

Human glioblastoma U87MG (ATCC HTB-14), human cervical carcinoma HeLa (ATCC CCL-2), human colorectal adenocarcinoma Caco-2 (ECACC 86010202), and human embryonic kidney HEK-293 (ATCC CRL-1573) cells were cultured in Dulbecco’s modified Eagle’s medium (DMEM). Par-4 wild-type (Par-4^+/+^) and Par-4 knockout (Par-4^-/-^) mouse embryonic fibroblasts (MEFs), kindly provided by Prof. Vivek Rangnekar (University of Kentucky, Lexington, KY, USA), were also cultured in DMEM. Human prostate carcinoma PC3 (ATCC CRL-1435) and human breast cancer MCF7 (ATCC HTB-22) cells were maintained in RPMI 1640 GlutaMAX medium. Human non-small-cell lung cancer Calu-1 (ECACC 93120818) and human colorectal adenocarcinoma HT-29 (ATCC HTB-38) cells were cultured in McCoy’s 5A medium. All cells were maintained at 37 °C in a humidified atmosphere containing 5% CO₂. Culture media were supplemented with 10% heat-inactivated fetal bovine serum (FBS), penicillin (50 IU/mL), and streptomycin (50 µg/mL). All cell lines were routinely tested and confirmed to be mycoplasma-free. Mycoplasma contamination was assessed quarterly using the MycoAlert™ mycoplasma detection kit (Lonza, Basel, Switzerland).

### Glucose starvation of cell Culture

Glucose starvation was performed when cells reached approximately 70% confluency. Cells were washed twice with PBS. Complete medium was replaced with DMEM or RPMI lacking glucose and sodium pyruvate and supplemented with 10% dialyzed FBS.

Where indicated, cells were treated with z-VAD-fmk (50 µM), BAF (500 nM), SPA (1 µM), AUT (5 µM), SNG (3 µM), RSL3 (5 µM), Nec-1 (10 µM), GSK872 (10 µM), Fer-1 (10 µM), Sod-Py (5 mM), PEP (5 mM), Salu (10 µM), GSK2656157 (2 µM), CA-7 (1 µM), Era (2 µM), SLS (500 µM), ML385 (5 µM), NAM (30 µM), NA (30 µM), DTT (500 µM), TCEP (500 µM), MG132 (10 µg/mL) and CHX (20 µg/mL).

### ATP level measurement

Intracellular ATP levels were measured using the CellTiter-Glo Luminescent Cell Viability Assay (Promega, Madison, WI, USA; Cat. no. G7571) according to the manufacturer’s instructions. Briefly, 10,000 cells per well were seeded into 96-well plates 24 h prior to measurement. Following the indicated treatments, 100 µL of premixed CellTiter-Glo reagent was added to each well, and the plates were incubated for 10 min at room temperature with gentle shaking on an orbital shaker. Luminescence was measured using an EnSpire™ multimode plate reader (PerkinElmer, Waltham, MA, USA).

### Cytotoxicity assay

Cell death was quantified using the CytoTox-ONE™ Homogeneous Membrane Integrity Assay (Promega, Madison, WI, USA; Cat. no. G7891) according to the manufacturer’s instructions. Briefly, 10,000 cells were seeded in 96-well plates and subjected to the indicated treatments. Following glucose starvation, CytoTox-ONE™ reagent was added directly to each well and incubated at room temperature for 10 min with gentle shaking to allow conversion of the substrate by released lactate dehydrogenase (LDH). The reaction was terminated by addition of the stop solution, and fluorescence was measured using an EnSpire™ multimode plate reader (PerkinElmer, Waltham, MA, USA).

### Propidium iodide (PI) uptake assay for cell Death

Cell death was assessed by PI uptake. Following glucose starvation, culture medium containing floating cells was collected and combined with trypsinized adherent cells, followed by centrifugation. The cell pellet was washed once with PBS and resuspended in 1X binding buffer containing PI (10 µg/mL). Cells were incubated for 15 min at room temperature in the dark and subsequently analyzed by flow cytometry using a BD FACS Canto II analyzer (BD Biosciences, San Jose, CA, USA). Data acquisition and analysis were performed using BD FACS Diva.

### Crystal violet staining

Cell viability and clonogenic growth were assessed by crystal violet staining. Briefly, cells were seeded in appropriate culture plates and subjected to glucose starvation. Following starvation, cells were washed gently with PBS and fixed with 4% paraformaldehyde for 15 min at room temperature. Fixed cells were then stained with 0.25% (w/v) crystal violet solution prepared in 50% methanol for 20 min at room temperature. Excess stain was removed by washing thoroughly with distilled water, and plates were air-dried. Stained cells were imaged Olympus IX73 microscope (Olympus, Tokyo, Japan).

### Transmission Electron Microscopy (TEM)

Following glucose starvation, cells were harvested, pelleted, and washed twice with PBS prior to fixation. Cell pellets were cryo-fixed within milliseconds at 2000 bar under liquid nitrogen using a high-pressure freezer (Leica Microsystems, Wetzlar, Germany). After vitrification, the specimen pod was automatically released into liquid nitrogen. While maintained under liquid nitrogen, the flat specimen carrier was separated from the pod using precooled fine-tipped tweezers and transferred to a cryo-transfer storage box for subsequent freeze substitution. Freeze substitution was performed using an automatic freeze substitution unit (Leica Microsystems, Heerbrugg, Switzerland) in 10 mL of cold, dry absolute acetone containing 1% (w/v) osmium tetroxide. Samples were gradually warmed from -90 °C to 0 °C at a rate of 2 °C per hour, with incubation steps of 8 h at -60 °C and -30 °C. Samples were then transferred to room temperature in a closed container to prevent condensation and rinsed with absolute acetone (3 × 5 min). Samples were infiltrated sequentially with 30%, 60%, and 100% Epon resin for 3 h each. Fresh Epon was exchanged, and samples were embedded and polymerized at 60 °C. Ultrathin sections were prepared at room temperature using an ultramicrotome equipped with a diamond knife and examined using a Talos F200X transmission electron microscope (Thermo Fisher Scientific, Waltham, MA, USA) operated in (STEM) mode.

### Plasmids and transient transfection

The following plasmids were used: pCMV6-Myc-DDK-tagged Par-4 (RC202733), pCMV6-Myc-DDK-tagged SLC7A11 (RC204136), and the pCMV6 Entry Myc-DDK empty vector (PS100001) from OriGene Technologies (Rockville, MD, USA). NC16 pcDNA3.1-FLAG NRF2 (36971), mRFP-EGFP-LC3 (ptfLC3) (21074), and pDsRed2-KEAP1 (21551) were obtained from Addgene (Watertown, MA, USA). Transient DNA transfections were performed using EndoFectin™ Max Transfection Reagent (GeneCopoeia, Rockville, MD, USA) according to the manufacturer’s instructions.

### siRNA Transfection

Control siRNA (siCont) (SC-37007), siAtg5 (SC-41445), siAtg7 (SC-41447), siP62/SQSTM1 (SC-29679), siPar-4 (SC-36190), and siRIPK1 (SC-36426) were purchased from Santa Cruz Biotechnology (Dallas, TX, USA) and used for gene silencing. Cells were seeded into 6-well plates and cultured for 24 h to reach approximately 60% confluence. Cells were transfected with siCont or the indicated gene-specific siRNAs using HiPerFect Transfection Reagent (301705; QIAGEN, Hilden, Germany) according to the manufacturer’s instructions. Twenty-four hours after transfection, cells were subjected to glucose starvation and subsequently harvested for immunoblotting or cytotoxicity analyses, as indicated.

### CRISPR/Cas9-Mediated Knockout of Par-4

CRISPR/Cas9 gene-editing technology was used to generate stable Par-4 knockout U87MG cells. Lentiviral CRISPR/Cas9 plasmids, including pLV[2CRISPR]-hCas9:T2A:Puro-U6>hPAWR[sgRNA#281]-U6>hPAWR[sgRNA#312] (VB200608-1979enn) and the scramble sgRNA lentiviral control vector pLV[CRISPR]-hCas9/Puro-U6>Scramble gRNA1 (VB010000-9355sqw) were purchased from VectorBuilder (Chicago, IL, USA). The sequences of sgRNAs used were as follows:

Human Par-4 sgRNA#281: AGTTCACGCCCCCGGGACCG;

Human Par-4 sgRNA#312: ACCGCCGCCCCAGCGTGACG

Lentiviral particles were produced in HEK293T cells using the Lenti-Pac™ HIV Expression Packaging Kit (GeneCopoeia, Rockville, MD, USA) according to the manufacturer’s instructions. U87MG cells were infected with lentivirus in the presence of 5 µg/mL polybrene. Transduced cells were selected with puromycin (0.2 µg/mL) for 5-7 days to generate pooled stable knockout populations. Par-4 deletion was confirmed by WB analysis prior to use in downstream cellular assays.

### Lentiviral-mediated shRNA transduction of Par-4, NRF2, and SLC7A11

Caco-2 cells were transduced with lentiviral vectors carrying shRNA targeting Par-4 (human Par-4 shRNA lentiviral particles; SC-36190-V; Santa Cruz Biotechnology, Dallas, TX, USA). Scrambled control shRNA lentiviral particles (SC-108080; Santa Cruz Biotechnology) were used as controls. Cells were seeded into 24-well plates (5 × 10^4^ cells/well) and grown to approximately 50% confluence prior to infection. Viral transduction was performed in the presence of polybrene (5 µg/mL). To generate stable knockdown cell lines, transduced cells were selected with puromycin dihydrochloride (0.3 µg/mL) for 2 weeks. Efficient Par-4 knockdown was confirmed by immunoblotting. shRNA constructs targeting NRF2 (TL311194), SLC7A11 (TL309282), and scrambled control shRNA (TR30021) in a lentiviral GFP vector were obtained from OriGene Technologies (Rockville, MD, USA). The sequences of the shRNAs used were as follows:

shNRF2-1: CCAGTCTTCATTGCTACTAATCAGGCTCA

shNRF2-2: TGACTTCAGTCAGCGACGGAAAGAGTATG

shSLC7A11-1: CCACCATCTCCAAAGGAGGTTACCTGCAG

shSLC7A11-2: CCAGATATGCATCGTCCTTTCAAGGTGCC

shCont: GCACTACCAGAGCTAACTCAGATAGTACT

Lentiviruses carrying these shRNAs were produced in HEK293T cells using the Lenti-Pac™ HIV Expression Packaging Kit (GeneCopoeia, Rockville, MD, USA) according to the manufacturer’s instructions. U87MG cells were infected with lentivirus in the presence of polybrene (5 µg/mL) and selected with puromycin (0.2 µg/mL) to establish stable knockdown lines. Scrambled shRNA served as a control. Knockdown efficiency was verified by WB analysis.

### RNA-Seq

#### RNA Isolation and Purification

Total RNA was extracted from WT-U87MG and Par-4-KO U87MG cells (1 × 10^6^ cells per 3 mL plate) cultured in the presence or absence of glucose using the RNeasy Mini Kit according to the manufacturer’s instructions. RNA purity was assessed by absorbance ratios using a NanoDrop 2000 spectrophotometer (Thermo Fisher Scientific, Waltham, MA, USA).

### RNA-Seq Library Preparation, Sequencing, and Processing

RNA quality was evaluated using the RNA integrity number (RIN) on a TapeStation 4200 (Agilent Technologies, Santa Clara, CA, USA), and RNA concentration was measured using a Qubit 4 Fluorometer. RNA-seq libraries were prepared from 250 ng of total RNA using the NEBNext Ultra II RNA Library Prep Kit (New England Biolabs, MA, USA) following the manufacturer’s protocol. Poly(A)+ RNA was isolated using oligo(dT) magnetic beads, fragmented, and reverse-transcribed using random primers. Second-strand cDNA synthesis, end repair, A-tailing, and adapter ligation were performed using NEBNext adapters, followed by 12 cycles of PCR amplification to generate 350-400 bp fragments, including adapters. Library size and quality were assessed using TapeStation 4200. Library quantification was performed by qPCR using KAPA Library Quantification Kits (#KK4835; Kapa Biosystems, Wilmington, MA, USA). Pooled libraries were sequenced on an Illumina NextSeq 500/550 platform using a paired-end Mid Output v2 kit (150 cycles; Illumina, San Diego, CA, USA). Human reference genome and gene annotation files were obtained from the NCBI database. Raw sequencing reads were filtered to generate high-quality clean data, which were used for all downstream analyses.

### Bioinformatic and Computational Analysis

Raw FASTQ files were assessed using FastQC v0.11.5 and trimmed with Trimmomatic v0.36 using the parameters ILLUMINACLIP:trimmomatic_adapter.fa:2:30:10, TRAILING:3, LEADING:3, SLIDINGWINDOW:4:15, and MINLEN:36. [60] Trimmed reads were further processed using Fastp to remove poly-G tails and NextSeq-specific artifacts, [61] followed by re-evaluation with FastQC v0.11.5.

Reads were aligned to the human reference genome GRCh38.p4 using HISAT2 with default parameters and the -dta flag. [62] SAM files were converted to sorted BAM files using SAMtools v1.3.1. [63] Gene-level read counts were generated using HTSeq-count v0.6.1p1 with parameters (-s no -t exon -i gene_id). [64] Transcript abundance was estimated using StringTie v1.3.0, followed by transcriptome merging and re-quantification using the merged GTF file. [65] RNA-seq quality metrics were generated using Qualimap v2.2.2. [66] Differential gene expression analysis between glucose-starved and control samples was performed using DESeq2 via the NASQAR web-based platform, [67] with surrogate variable analysis applied for batch-effect correction. Volcano plots and heatmaps were generated using Galaxy and pheatmap packages in R (V 4.5.1). Heatmaps and bar plots were generated (P < 0.05) for selected differentially expressed genes associated with ER stress, NRF2 and cell death-related pathways. KEGG and GO pathway analyses were performed using the ShinyGO 0.80 tool.

### Protein Lysate Preparation and WB Analysis (Reducing and Non-reducing)

Cells were lysed in ice-cold RIPA buffer containing 50 mM Tris-HCl (pH 7.4), 1% NP-40, 40 mM NaF, 10 mM NaCl, 10 mM Na₃VO₄, 1 mM PMSF, 10 mM DTT, and EDTA-free protease inhibitor cocktail. Whole-cell lysates were clarified by centrifugation at 14,000 × g for 15 min at 4°C, and protein concentrations were determined using the Pierce BCA Protein Assay Kit.

After quantification, lysates were divided into two aliquots. One aliquot was prepared for non-denaturing analysis, while the second aliquot was denatured by addition of β-mercaptoethanol to a final concentration of 2%. All samples were heated at 95°C for 3 min prior to SDS-PAGE. Equal amounts of protein were resolved on 6-15% SDS-polyacrylamide gels and transferred to nitrocellulose membranes using a wet transfer system (Bio-Rad Laboratories, Hercules, CA, USA). Membranes were blocked with 5% non-fat dry milk in Tris-buffered saline containing 0.1% Tween-20 (TBST) and incubated with primary antibodies as indicated. Following three washes with TBST, membranes were incubated with HRP-conjugated goat anti-mouse or anti-rabbit secondary antibodies for 2 h at room temperature. Protein signals were detected using SuperSignal™ West Pico Plus or SuperSignal™ West Femto Maximum Sensitivity substrate and imaged using the GeneGnome imaging system (Syngene, Frederick, MD, USA). Band intensities were quantified using Image Studio Lite software version 5.2.5 (LI-COR Biosciences).

Primary and secondary antibodies were used at the indicated dilutions: anti-CHOP (1:500), anti-ATF3 (1:500), anti-ATF4 (1:1000), anti-HSPA5 (1:1000), anti-phospho-eIF2α (Ser51; 1:1000), anti-eIF2α (1:1000), anti-phospho-IRE1α (Ser724; 1:1000), anti-IRE1α (1:1000), anti-caspase-3 (1:1000), anti-PARP (1:2000), anti-phospho-RIPK1 (Ser166; Cell Signaling Technology, 1:1000), anti-phospho-RIPK1 (Proteintech, 1:1000), anti-RIPK1 (1:2000), anti-phospho-RIPK3 (Ser227; 1:1000), anti-RIPK3 (1:1000), anti-phospho-MLKL (Ser358; 1:500), anti-MLKL (1:1000), anti-LC3-II (D11) XP (1:1000), anti-NRF2 (1:1000), anti-SLC7A11 (1:1000), anti-HMOX1 (1:1000), anti-Atg5 (1:500), anti-Atg7 (1:500), anti-filamin A (FLNA; 1:1000), anti-filamin B (1:1000), anti-myosin IIa (1:1000), anti-myosin IIb (1:1000), anti-drebrin (1:2000), anti-DsRed (1:2000), anti-Par-4 (1:1000), anti-actin (1:1000), anti-KEAP1 (1:1000), and anti-p62/SQSTM1 (1:1000). Horseradish peroxidase (HRP)-conjugated secondary antibodies included Peroxidase AffiniPure goat anti-mouse IgG (1:1000) and Peroxidase AffiniPure goat anti-rabbit IgG (1:1000).

### Immunoprecipitation (IP)

Immunoprecipitation assays were performed using the Pierce™ Direct IP Kit according to the manufacturer’s instructions. Briefly, 5 µg of primary antibody against human KEAP1 was chemically immobilized onto the coupling resin. Cells were lysed in IP lysis buffer, protein concentrations were determined, and 400 µg of total protein was incubated with the antibody-coupled resin in a spin column. The columns were incubated overnight at 4°C on a rotating platform. Eluted proteins were subsequently subjected to WB analysis for protein detection and validation.

### RNA Isolation and quantitative real-time PCR (qRT-PCR)

RNA was isolated from cells using the RNeasy Mini Kit (#74104; QIAGEN, Valencia, CA, USA) according to the manufacturer’s instructions. Quantitative real-time PCR was performed using the Power SYBR Green® RNA-to-CT™ One-Step Kit (#4391178; Applied Biosystems, Foster City, CA, USA), and reactions were run on a StepOnePlus™ Real-Time PCR System (Applied Biosystems). Reactions were performed in triplicate according to the manufacturer’s protocol. Data were normalized to the internal control GAPDH, and relative expression levels were calculated using the 2-ΔΔCt method. Primers were synthesized and desalted by Integrated DNA Technologies (Coralville, IA, USA). The following primers were used:

KEAP1, 5’ GCT GAT GAG GGT CAC CAG TT 3’ (forward) and 5’ CCA ACT TCG CTG AGC AGA TT 3’ (reverse); Par-4, 5’ GCC GCA GAG TGC TTA GAT GAG 3’ (forward) and 5’ GCA GAT AGG AAC TGC CTG GAT C 3’ (reverse); HMOX1, 5’ AAG ACT GCG TTC CTG CTC AA 3’ (forward) and 5’ GGG CAG AAT CTT GCA CTT TGT 3’ (reverse); SLC7A11, 5’ATG CAG TGG CAG TGA CCT TT 3’ (forward) and 5’GGC AAC AAA GAT CGG AAC TG 3’ (reverse); NRF2, 5’GCT CAT ACT CTT TCC GTC GC 3’ (forward) and 5’ATC ATG ATG GAC TTG GAG CTG 3’ (reverse); and GAPDH, 5’ GTC AGT GGT GGA CCT GAC CT 3’ (forward) and 5’ TGA GCT TGA CAA AGT GGT CG 3’ (reverse).

### Determination of Autophagic Flux

The tandem fluorescent reporter construct mRFP-GFP-LC3 (ptfLC3; Addgene plasmid #21074, Watertown, MA, USA) was used to monitor autophagic flux based on the differential pH stability of GFP and mRFP. GFP fluorescence is quenched in acidic environments, whereas mRFP remains stable within lysosomes. Accordingly, autophagosome formation is indicated by yellow puncta (GFP^+^/RFP^+^), which convert to red puncta (GFP^−^/RFP^+^) following fusion of autophagosomes with lysosomes. Stable ptfLC3-expressing U87MG cells were transfected with control siRNA (siCont) or siPar-4. Following transfection, cells were subjected to glucose starvation for 8 h. Fluorescence images were acquired using an Olympus IX73 fluorescence microscope (Olympus, Tokyo, Japan). **NADP/NADPH Assay**

The NADP/NADPH Assay Kit-WST-8 (N510-10) was purchased from Dojindo Molecular Technologies (Munich, Germany). NADP/NADPH levels were measured according to the manufacturer’s instructions. Briefly, cells were subjected to glucose starvation, and cell lysates were prepared using the provided extraction buffer followed by centrifugation. The resulting supernatant was divided into two aliquots, one of which was heated at 60°C for 30 min to decompose NADP^+^. Both aliquots were then transferred to a 96-well plate, and glucose-6-phosphate dehydrogenase (G6PDH) working solution and chromogenic reagent were added. In this assay, NADP^+^ is enzymatically reduced to NADPH by G6PDH, and NADPH subsequently reduces WST-8 to formazan. The amount of formazan produced, which is proportional to the NADPH level, was measured at 450 nm using an EnSpire™ microplate reader ((PerkinElmer, Waltham, MA, USA).

### Quantification and Statistical Analysis

Statistical analyses were performed using GraphPad Prism 10 software. Data are presented as mean ± standard deviation (SD) or mean ± standard error of the mean (SEM), as indicated. Unless otherwise stated, experiments were performed in at least three independent biological replicates (n ≥ 3). Comparisons between two groups were performed using an unpaired two-tailed Student’s t test. For comparisons involving more than two groups, one-way ANOVA followed by Bonferroni post hoc test was applied. Statistical significance is indicated as follows: *P < 0.05, **P < 0.01, ***P < 0.001, and ****P < 0.0001. A P value < 0.05 was considered statistically significant.

## Acknowledgments

We acknowledge the NYUAD Core Technology Platform for their support.

## Author contribution statement

F.T. conceptualized and designed the project. F.T., S.G., A.R.C., K.S., S.P., A.A., and A.A.N. designed and performed experiments and analyzed the data. S.G. supervised the project. V.M.R. provided critical input in study design and generated the Par-4^+/+^ and Par-4^-/-^ knockout MEFs. F.T. and S.P. generated stable knockdown cell lines. S.P. performed immunoprecipitation experiments and assisted with FACS analysis and qRT-PCR. A.R.C. performed MEF-related experiments. A.A and S.T. prepared samples for transmission electron microscopy (TEM), and A.A. acquired the TEM images. M.S. conducted RNA sequencing experiments. N.D. and M.A. performed bioinformatic analyses. F.T. wrote the manuscript with input from S.G., K.S., A.R.C., S.P., and A.A. All authors reviewed, commented on, and approved the final manuscript.

## Data availability

RNA-Seq data generated in this study are available in the Gene Expression Omnibus (GSE356542). Other data is provided within the manuscript or supplementary information files.

## Supplementary information

**Supplementary Fig. 1.**
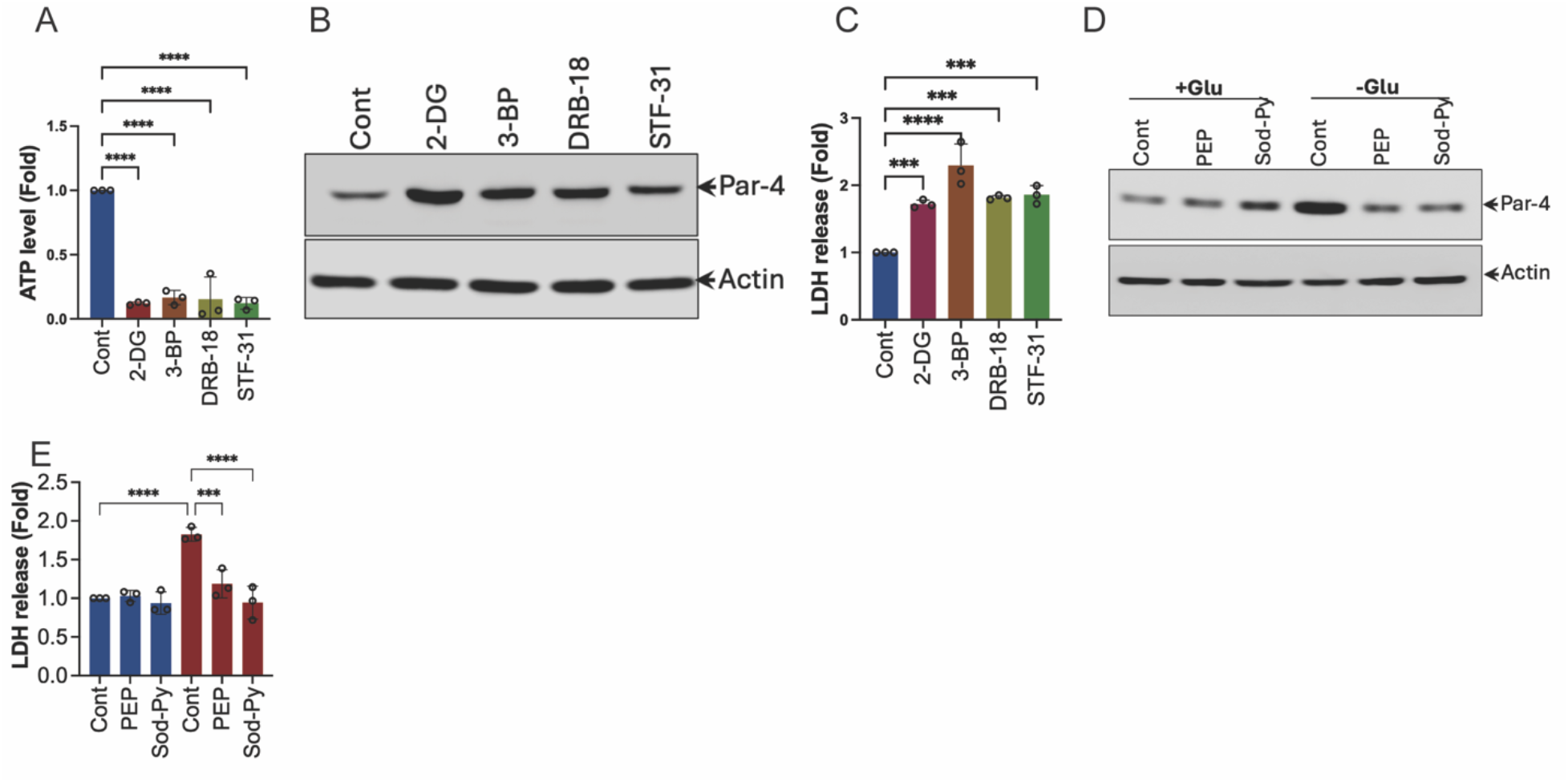
Additional data relating to Par-4 activation during metabolic stress. (A-C) Caco-2 cells were treated with metabolic inhibitors for 24 h. (A) Intracellular ATP measured, (B) Par-4 expression by WB, and (C) cytotoxicity by LDH release was assessed. Data are mean ± SD (n = 3). ***p < 0.001; ****p < 0.0001. (D-E) Caco-2 cells were subjected to glucose starvation in the presence or absence PEP or Sod-Py. (D) Par-4 expression by WB, and (E) LDH release. Data are mean ± SD (n = 3). ***p < 0.001; ****p < 0.0001.

**Supplementary Fig. 2.**
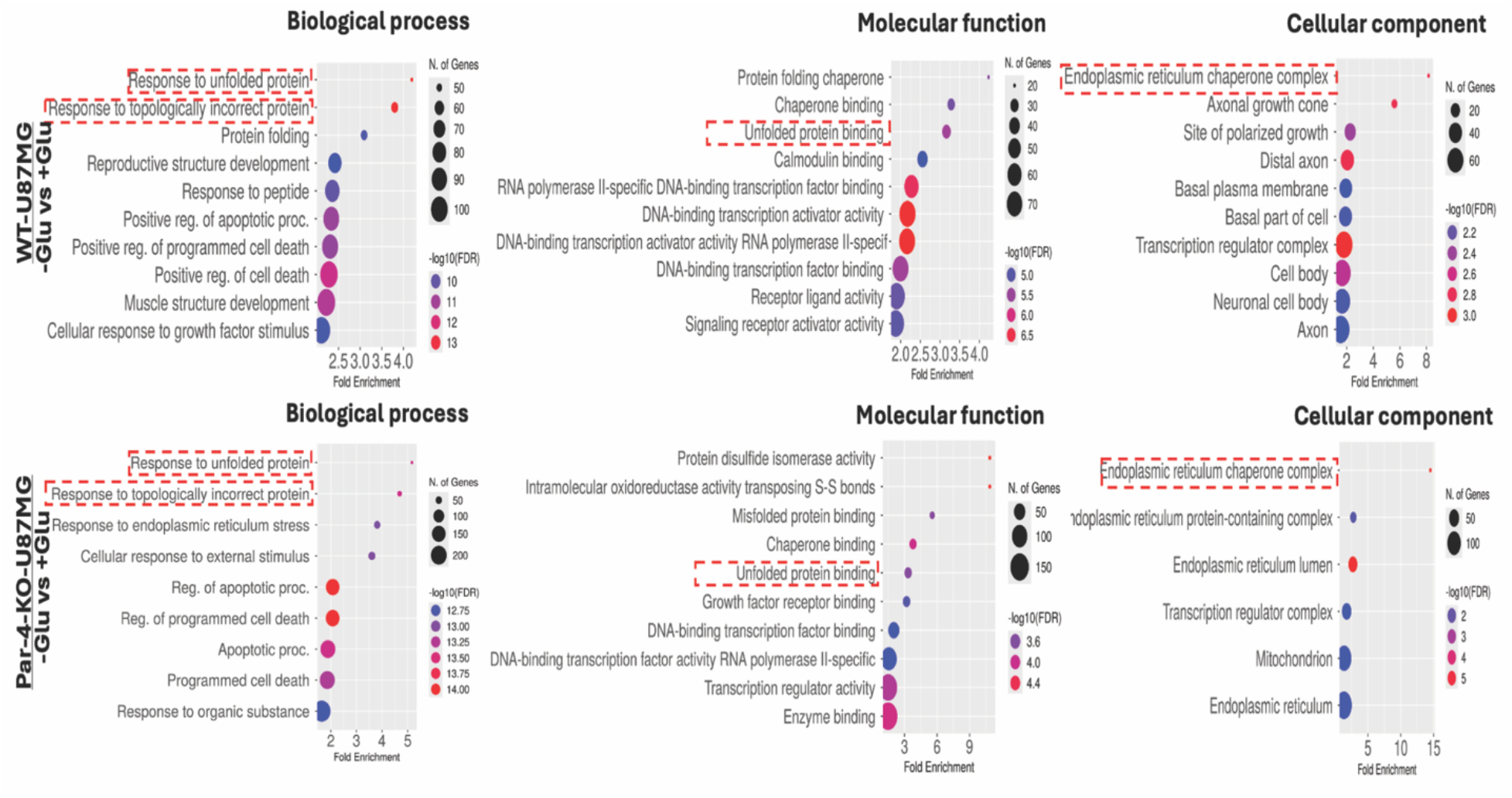
GO analysis: ER stress and unfolded protein response enrichment after glucose starvation. GO enrichment of upregulated genes in WT and Par-4-KO-U87MG cells following glucose starvation, shown for Biological Process, Molecular Function, and Cellular Component categories. Bubble size indicates number of genes; color indicates −log10(FDR).

**Supplementary Fig. 3.**
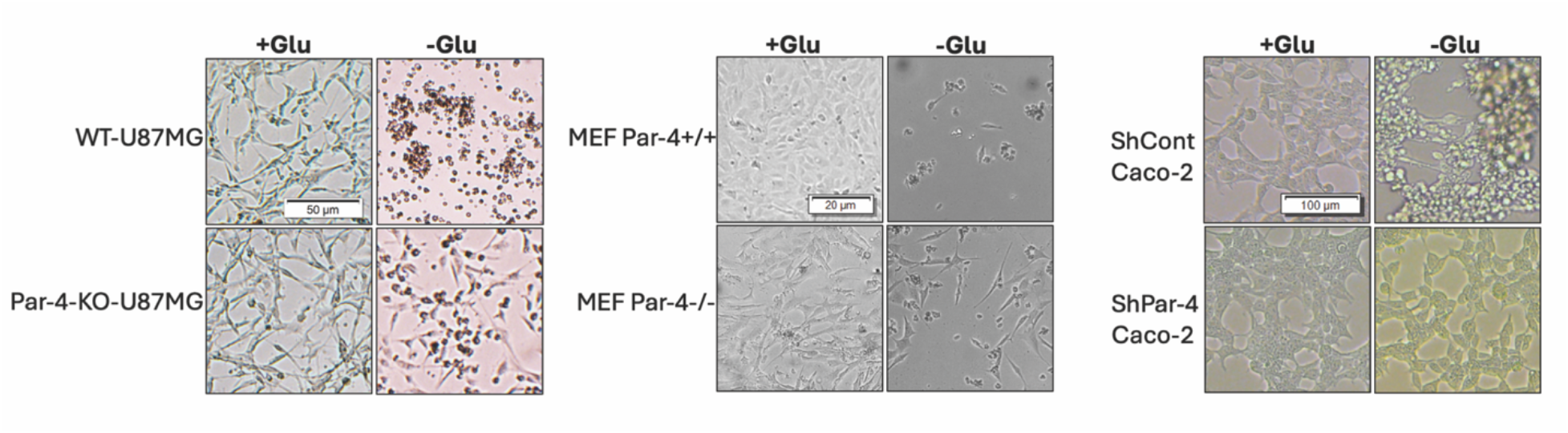
Morphological changes induced by glucose starvation in multiple cell types. Representative phase-contrast images (scale bars indicated) of U87MG (WT and Par-4 KO), Caco-2 (shCont and shPar-4), and MEFs (Par-4^+/+^ and Par-4^−/−^) subjected to glucose starvation.

**Supplementary Fig. 4.**
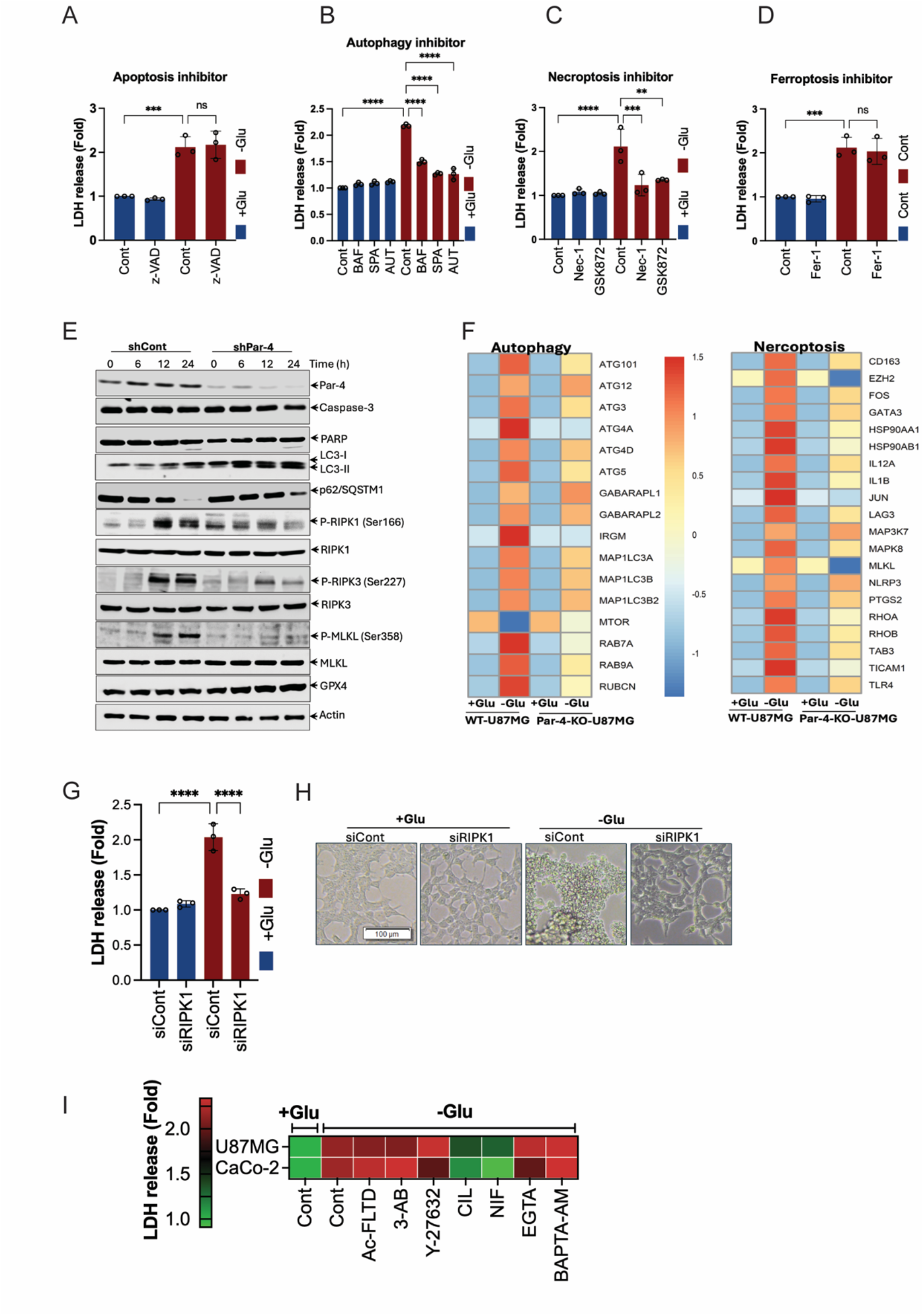
Contribution of multiple regulated cell-death pathways in glucose starvation-induced cytotoxicity. (A-D) LDH release measured in Caco-2 cells cultured in the presence or absence of glucose and treated with inhibitors of (A) apoptosis, (B) autophagy, (C) necroptosis, or (D) ferroptosis. Data mean ± SD (n = 3). ns = not significant; **p < 0.01; ***p < 0.001; ****p < 0.0001. (E) WB of indicated proteins in shCont and shPar-4 Caco-2 cells subjected to glucose starvation for the times shown. (F) Heatmaps showing relative expression of autophagy- and necroptosis-related genes in WT and Par-4-KO-U87MG in the presence or absence of glucose. (G and H) Caco-2 cells transfected with control or RIPK1 siRNA were glucose starved and (G) LDH was measured (mean ± SD, n = 3). ****p < 0.0001; (H) representative phase-contrast images (scale bar 100 µm). (I) Heatmap summarizing LDH release in U87MG and Caco-2 cells treated with the indicated inhibitors under glucose starvation.

**Supplementary Fig. 5.**
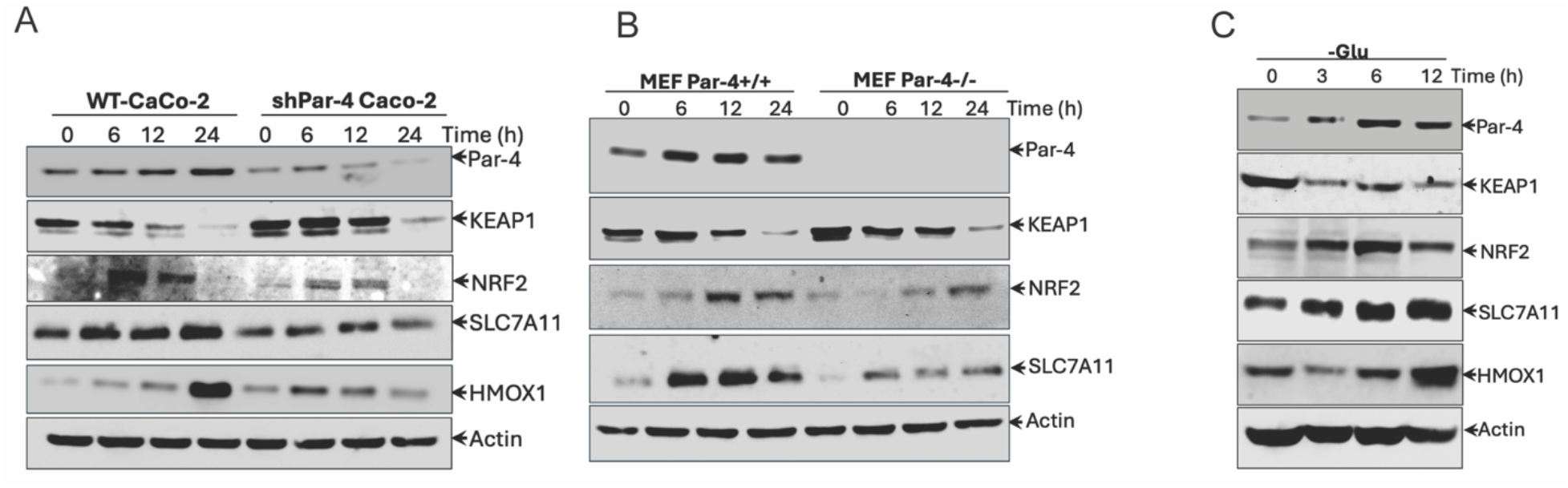
Metabolic stress induces NRF2 pathway activation in multiple cell types. (A-C). WB analysis of the indicated proteins in (A) WT and shPar-4 Caco-2 cells, (B) MEFs (Par-4^+/+^ and Par-4^−/−^), and (C) HeLa cells subjected to glucose starvation for indicated times.

**Supplementary Fig. 6.**
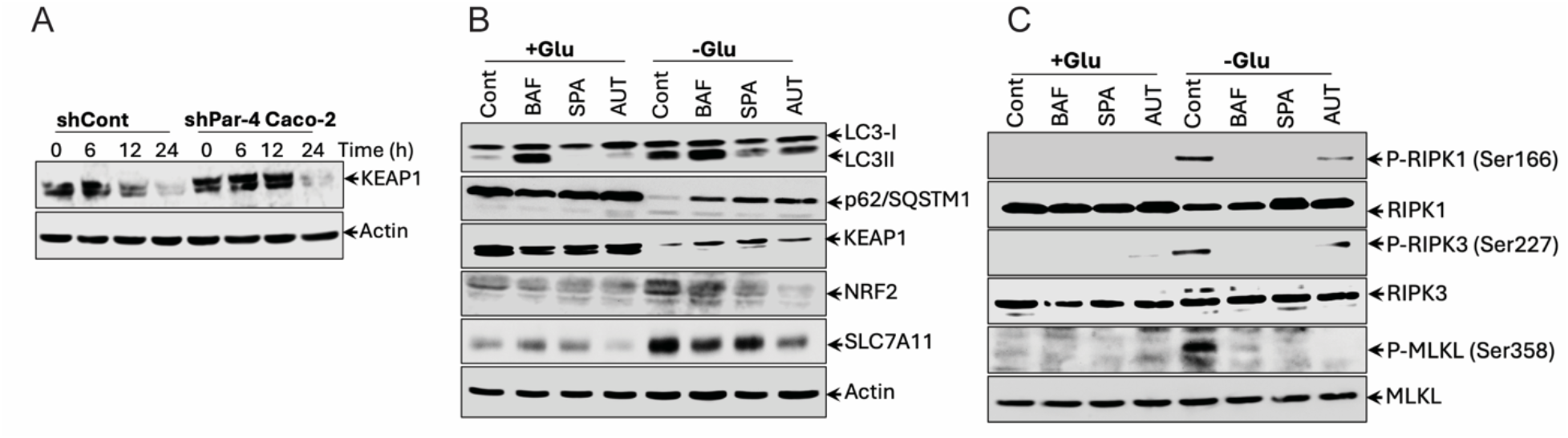
Autophagy regulates KEAP1-NRF2 signaling and necroptosis during glucose starvation in Caco-2 cells. (A) CHX chase of KEAP1 in WT and shPar-4 Caco-2. WB for KEAP1 and actin. (B and C) Caco-2 cells were cultured in the presence or absence of glucose and treated with BAF, SPA, or AUT. Whole-cell lysates were analyzed by WB for (B) LC3, p62, KEAP1, NRF2, SLC7A11, and actin, and (C) necroptosis markers.

**Supplementary Fig. 7.**
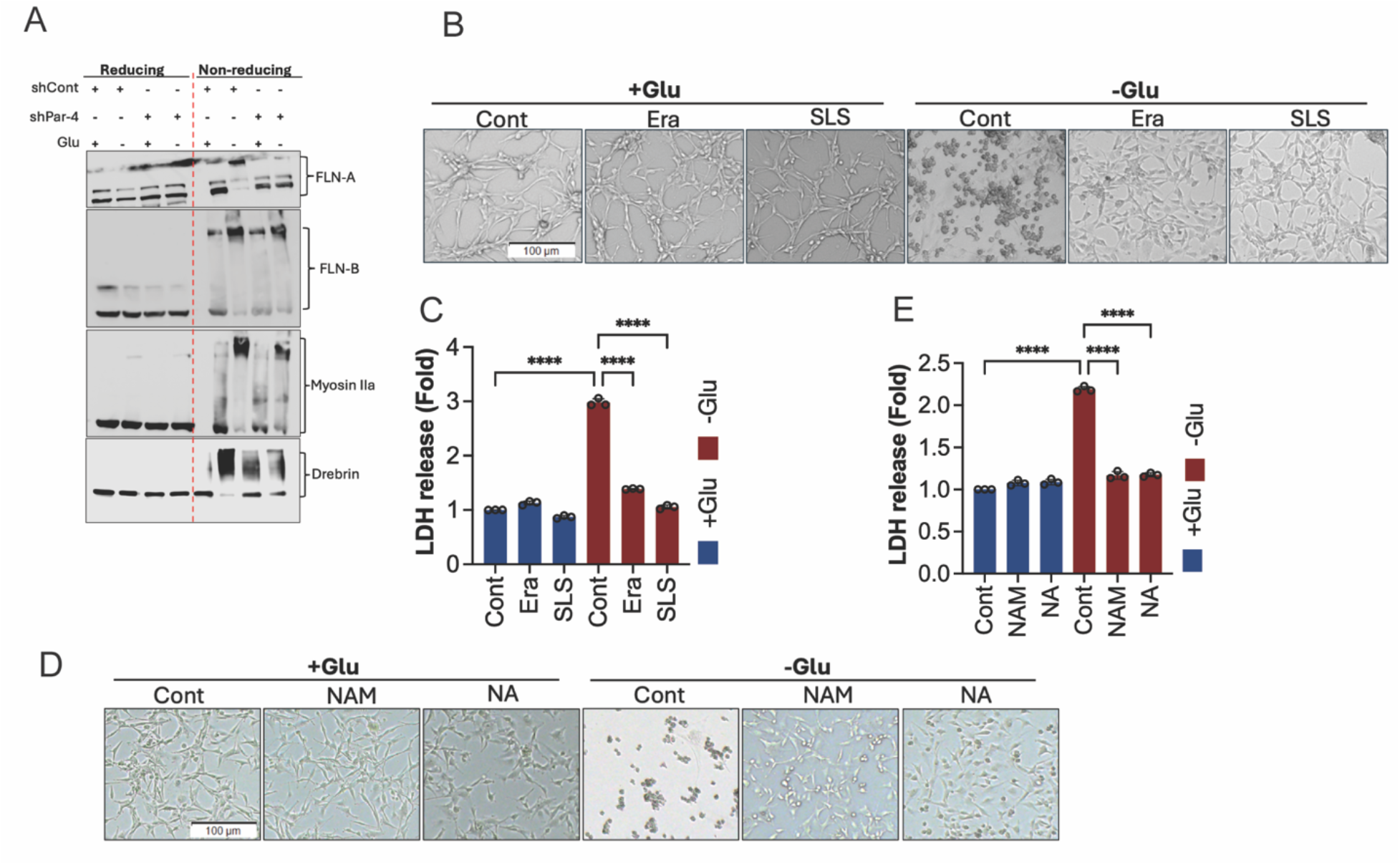
Par-4-dependent necroptosis during metabolic stress requires disulfidptosis. (A) shCont or shPar-4 Caco-2 cells were cultured in the presence or absence of glucose; lysates analyzed under reducing or non-reducing conditions for FLNA, FLNB, myosin IIA, and drebrin by WB. (B) Representative phase-contrast images of Caco-2 cells treated with Era or SLS in the presence or absence of glucose. (C) LDH release in Caco-2 cells treated with Era or SLS in the presence or absence of glucose. Data are mean ± SD (n = 3). ****p < 0.0001. (D) Representative phase-contrast images of Caco-2 cells treated with NAM or NA in the presence or absence of glucose. (E) LDH release in Caco-2 cells treated with NAM or NA in the presence or absence of glucose. Data are mean ± SD (n = 3). ****p < 0.0001.

## References

1. Hanahan D, Weinberg RA. Hallmarks of cancer: the next generation. Cell. 2011;144(5):646–74. doi: 10.1016/j.cell.2011.02.013.

2. Vander Heiden MG, Cantley LC, Thompson CB. Understanding the Warburg effect: the metabolic requirements of cell proliferation. Science. 2009;324(5930):1029–33. doi: 10.1126/science.1160809.

3. Dang CV. Links between metabolism and cancer. Genes Dev. 2012;26(9):877–90. doi: 10.1101/gad.189365.112.

4. DeBerardinis RJ, Chandel NS. Fundamentals of cancer metabolism. Sci Adv. 2016;2(5):e1600200. doi: 10.1126/sciadv.1600200.

5. Ju HQ, Lin JF, Tian T, Xie D, Xu RH. NADPH homeostasis in cancer: functions, mechanisms and therapeutic implications. Signal Transduct Target Ther. 2020;5(1):231. doi: 10.1038/s41392-020-00326-0.

6. El Mjiyad N, Caro-Maldonado A, Ramirez-Peinado S, Munoz-Pinedo C. Sugar-free approaches to cancer cell killing. Oncogene. 2011;30(3):253–64. doi: 10.1038/onc.2010.466.

7. Chan DA, Sutphin PD, Nguyen P, Turcotte S, Lai EW, Banh A, et al. Targeting GLUT1 and the Warburg effect in renal cell carcinoma by chemical synthetic lethality. Sci Transl Med. 2011;3(94):94ra70. doi: 10.1126/scitranslmed.3002394.

8. Altman BJ, Rathmell JC. Metabolic stress in autophagy and cell death pathways. Cold Spring Harb Perspect Biol. 2012;4(9):a008763. doi: 10.1101/cshperspect.a008763.

9. Dalseno D, Gajic N, Flanagan L, Tait SWG. Cell death and cancer: Metabolic interconnections. Cell Rep. 2025;44(6):115804. doi: 10.1016/j.celrep.2025.115804.

10. MacFarlane M, Robinson GL, Cain K. Glucose--a sweet way to die: metabolic switching modulates tumor cell death. Cell Cycle. 2012;11(21):3919–25. doi: 10.4161/cc.21804.

11. Lee HY, Itahana Y, Schuechner S, Fukuda M, Je HS, Ogris E, et al. Ca(2+)-dependent demethylation of phosphatase PP2Ac promotes glucose deprivation-induced cell death independently of inhibiting glycolysis. Sci Signal. 2018;11(512). doi: 10.1126/scisignal.aam7893.

12. Kimmelman AC, White E. Autophagy and Tumor Metabolism. Cell Metab. 2017;25(5):1037–43. doi: 10.1016/j.cmet.2017.04.004.

13. Eskander G, Abdelhamid SG, Wahdan SA, Radwan SM. Insights on the crosstalk among different cell death mechanisms. Cell Death Discov. 2025;11(1):56. doi: 10.1038/s41420-025-02328-9.

14. Liu X, Nie L, Zhang Y, Yan Y, Wang C, Colic M, et al. Actin cytoskeleton vulnerability to disulfide stress mediates disulfidptosis. Nat Cell Biol. 2023;25(3):404–14. doi: 10.1038/s41556-023-01091-2.

15. Shimizu S, Kanaseki T, Mizushima N, Mizuta T, Arakawa-Kobayashi S, Thompson CB, et al. Role of Bcl-2 family proteins in a non-apoptotic programmed cell death dependent on autophagy genes. Nat Cell Biol. 2004;6(12):1221–8. doi: 10.1038/ncb1192.

16. Marino G, Niso-Santano M, Baehrecke EH, Kroemer G. Self-consumption: the interplay of autophagy and apoptosis. Nat Rev Mol Cell Biol. 2014;15(2):81–94. doi: 10.1038/nrm3735.

17. Goodall ML, Fitzwalter BE, Zahedi S, Wu M, Rodriguez D, Mulcahy-Levy JM, et al. The Autophagy Machinery Controls Cell Death Switching between Apoptosis and Necroptosis. Dev Cell. 2016;37(4):337–49. doi: 10.1016/j.devcel.2016.04.018.

18. Gao M, Monian P, Pan Q, Zhang W, Xiang J, Jiang X. Ferroptosis is an autophagic cell death process. Cell Res. 2016;26(9):1021–32. doi: 10.1038/cr.2016.95.

19. Cheratta AR, Thayyullathil F, Pallichankandy S, Subburayan K, Alakkal A, Galadari S. Prostate apoptosis response-4 and tumor suppression: it’s not just about apoptosis anymore. Cell Death Dis. 2021;12(1):47. doi: 10.1038/s41419-020-03292-1.

20. Cook J, Krishnan S, Ananth S, Sells SF, Shi Y, Walther MM, et al. Decreased expression of the pro-apoptotic protein Par-4 in renal cell carcinoma. Oncogene. 1999;18(5):1205–8. doi: 10.1038/sj.onc.1202416.

21. Moreno-Bueno G, Fernandez-Marcos PJ, Collado M, Tendero MJ, Rodriguez-Pinilla SM, Garcia-Cao I, et al. Inactivation of the candidate tumor suppressor par-4 in endometrial cancer. Cancer Res. 2007;67(5):1927–34. doi: 10.1158/0008-5472.CAN-06-2687.

22. Nagai MA, Gerhard R, Salaorni S, Fregnani JH, Nonogaki S, Netto MM, et al. Down-regulation of the candidate tumor suppressor gene PAR-4 is associated with poor prognosis in breast cancer. Int J Oncol. 2010;37(1):41–9. doi: 10.3892/ijo_00000651.

23. Johnstone RW, Tommerup N, Hansen C, Vissing H, Shi Y. Mapping of the human PAWR (par-4) gene to chromosome 12q21. Genomics. 1998;53(2):241–3. doi: 10.1006/geno.1998.5494.

24. Austruy E, Candon S, Henry I, Gyapay G, Tournade MF, Mannens M, et al. Characterization of regions of chromosomes 12 and 16 involved in nephroblastoma tumorigenesis. Genes Chromosomes Cancer. 1995;14(4):285–94. doi: 10.1002/gcc.2870140407.

25. Murty VV, Renault B, Falk CT, Bosl GJ, Kucherlapati R, Chaganti RS. Physical mapping of a commonly deleted region, the site of a candidate tumor suppressor gene, at 12q22 in human male germ cell tumors. Genomics. 1996;35(3):562–70. doi: 10.1006/geno.1996.0398.

26. Shrestha-Bhattarai T, Rangnekar VM. Cancer-selective apoptotic effects of extracellular and intracellular Par-4. Oncogene. 2010;29(27):3873–80. doi: 10.1038/onc.2010.141.

27. Zhao Y, Burikhanov R, Brandon J, Qiu S, Shelton BJ, Spear B, et al. Systemic Par-4 inhibits non-autochthonous tumor growth. Cancer Biol Ther. 2011;12(2):152–7. doi: 10.4161/cbt.12.2.15734.

28. Thayyullathil F, Rahman A, Pallichankandy S, Patel M, Galadari S. ROS-dependent prostate apoptosis response-4 (Par-4) up-regulation and ceramide generation are the prime signaling events associated with curcumin-induced autophagic cell death in human malignant glioma. FEBS Open Bio. 2014;4:763–76. doi: 10.1016/j.fob.2014.08.005.

29. Thayyullathil F, Cheratta AR, Pallichankandy S, Subburayan K, Tariq S, Rangnekar VM, et al. Par-4 regulates autophagic cell death in human cancer cells via upregulating p53 and BNIP3. Biochim Biophys Acta Mol Cell Res. 2020;1867(7):118692. doi: 10.1016/j.bbamcr.2020.118692.

30. Subburayan K, Thayyullathil F, Pallichankandy S, Cheratta AR, Alakkal A, Sultana M, et al. Tumor suppressor Par-4 activates autophagy-dependent ferroptosis. Commun Biol. 2024;7(1):732. doi: 10.1038/s42003-024-06430-z.

31. Subburayan K, Thayyullathil F, Pallichankandy S, Rahman A, Galadari S. Par-4-dependent p53 up-regulation plays a critical role in thymoquinone-induced cellular senescence in human malignant glioma cells. Cancer Lett. 2018;426:80–97. doi: 10.1016/j.canlet.2018.04.009.

32. Rasool RU, Nayak D, Chakraborty S, Katoch A, Faheem MM, Amin H, et al. A journey beyond apoptosis: new enigma of controlling metastasis by pro-apoptotic Par-4. Clin Exp Metastasis. 2016;33(8):757–64. doi: 10.1007/s10585-016-9819-5.

33. Islam SS, Qassem K, Islam S, Parag RR, Rahman MZ, Farhat WA, et al. Genetic alterations of Keap1 confers chemotherapeutic resistance through functional activation of Nrf2 and Notch pathway in head and neck squamous cell carcinoma. Cell Death Dis. 2022;13(8):696. doi: 10.1038/s41419-022-05126-8.

34. Patel R, Saab K, Luo L, Ma Y, Osman RA, Williams NT, et al. Nrf2 Hyperactivation as a Driver of Radiotherapy Resistance and Suppressed Antitumor Immunity in Head and Neck Squamous Cell Carcinoma. Clin Cancer Res. 2025;31(19):4184–95. doi: 10.1158/1078-0432.CCR-25-0112.

35. Canning P, Sorrell FJ, Bullock AN. Structural basis of Keap1 interactions with Nrf2. Free Radic Biol Med. 2015;88(Pt B):101–7. doi: 10.1016/j.freeradbiomed.2015.05.034.

36. Kansanen E, Kuosmanen SM, Leinonen H, Levonen AL. The Keap1-Nrf2 pathway: Mechanisms of activation and dysregulation in cancer. Redox Biol. 2013;1(1):45–9. doi: 10.1016/j.redox.2012.10.001.

37. Taguchi K, Fujikawa N, Komatsu M, Ishii T, Unno M, Akaike T, et al. Keap1 degradation by autophagy for the maintenance of redox homeostasis. Proc Natl Acad Sci U S A. 2012;109(34):13561–6. doi: 10.1073/pnas.1121572109.

38. Palorini R, Cammarata FP, Balestrieri C, Monestiroli A, Vasso M, Gelfi C, et al. Glucose starvation induces cell death in K-ras-transformed cells by interfering with the hexosamine biosynthesis pathway and activating the unfolded protein response. Cell Death Dis. 2013;4(7):e732. doi: 10.1038/cddis.2013.257.

39. Hebbar N, Wang C, Rangnekar VM. Mechanisms of apoptosis by the tumor suppressor Par-4. J Cell Physiol. 2012;227(12):3715–21. doi: 10.1002/jcp.24098.

40. Cubillos-Ruiz JR, Bettigole SE, Glimcher LH. Tumorigenic and Immunosuppressive Effects of Endoplasmic Reticulum Stress in Cancer. Cell. 2017;168(4):692–706. doi: 10.1016/j.cell.2016.12.004.

41. Kroemer G, Marino G, Levine B. Autophagy and the integrated stress response. Mol Cell. 2010;40(2):280–93. doi: 10.1016/j.molcel.2010.09.023.

42. Pillai R, Hayashi M, Zavitsanou AM, Papagiannakopoulos T. NRF2: KEAPing Tumors Protected. Cancer Discov. 2022;12(3):625–43. doi: 10.1158/2159-8290.CD-21-0922.

43. Li T, Song Y, Wei L, Song X, Duan R. Disulfidptosis: a novel cell death modality induced by actin cytoskeleton collapse and a promising target for cancer therapeutics. Cell Commun Signal. 2024;22(1):491. doi: 10.1186/s12964-024-01871-9.

44. Gu Q, An Y, Xu M, Huang X, Chen X, Li X, et al. Disulfidptosis, A Novel Cell Death Pathway: Molecular Landscape and Therapeutic Implications. Aging Dis. 2024;16(2):917–45. doi: 10.14336/AD.2024.0083.

45. Patra KC, Hay N. The pentose phosphate pathway and cancer. Trends Biochem Sci. 2014;39(8):347–54. doi: 10.1016/j.tibs.2014.06.005.

46. Kang R, Zeh HJ, Lotze MT, Tang D. The Beclin 1 network regulates autophagy and apoptosis. Cell Death Differ. 2011;18(4):571–80. doi: 10.1038/cdd.2010.191.

47. Frank D, Vaux DL, Murphy JM, Vince JE, Lindqvist LM. Activated MLKL attenuates autophagy following its translocation to intracellular membranes. J Cell Sci. 2019;132(5). doi: 10.1242/jcs.220996.

48. Rubinstein AD, Kimchi A. Life in the balance - a mechanistic view of the crosstalk between autophagy and apoptosis. J Cell Sci. 2012;125(Pt 22):5259–68. doi: 10.1242/jcs.115865.

49. Towers CG, Wodetzki D, Thorburn A. Autophagy and cancer: Modulation of cell death pathways and cancer cell adaptations. J Cell Biol. 2020;219(1). doi: 10.1083/jcb.201909033.

50. Wang LJ, Chen PR, Hsu LP, Hsu WL, Liu DW, Chang CH, et al. Concomitant induction of apoptosis and autophagy by prostate apoptosis response-4 in hypopharyngeal carcinoma cells. Am J Pathol. 2014;184(2):418–30. doi: 10.1016/j.ajpath.2013.10.012.

51. Fan Z, Wirth AK, Chen D, Wruck CJ, Rauh M, Buchfelder M, et al. Nrf2-Keap1 pathway promotes cell proliferation and diminishes ferroptosis. Oncogenesis. 2017;6(8):e371. doi: 10.1038/oncsis.2017.65.

52. Adinolfi S, Patinen T, Jawahar Deen A, Pitkanen S, Harkonen J, Kansanen E, et al. The KEAP1-NRF2 pathway: Targets for therapy and role in cancer. Redox Biol. 2023;63:102726. doi: 10.1016/j.redox.2023.102726.

53. Dodson M, Redmann M, Rajasekaran NS, Darley-Usmar V, Zhang J. KEAP1-NRF2 signalling and autophagy in protection against oxidative and reductive proteotoxicity. Biochem J. 2015;469(3):347–55. doi: 10.1042/BJ20150568.

54. Komatsu M, Kurokawa H, Waguri S, Taguchi K, Kobayashi A, Ichimura Y, et al. The selective autophagy substrate p62 activates the stress responsive transcription factor Nrf2 through inactivation of Keap1. Nat Cell Biol. 2010;12(3):213–23. doi: 10.1038/ncb2021.

55. Cazanave SC, Wang X, Zhou H, Rahmani M, Grant S, Durrant DE, et al. Degradation of Keap1 activates BH3-only proteins Bim and PUMA during hepatocyte lipoapoptosis. Cell Death Differ. 2014;21(8):1303–12. doi: 10.1038/cdd.2014.49.

56. Shuai Y, Ma Z, Yuan P. Disulfidptosis: disulfide stress-induced novel cell death pathway. MedComm (2020). 2024;5(7):e579. doi: 10.1002/mco2.579.

57. Hong SM, Park CW, Kim SW, Nam YJ, Yu JH, Shin JH, et al. NAMPT suppresses glucose deprivation-induced oxidative stress by increasing NADPH levels in breast cancer. Oncogene. 2016;35(27):3544–54. doi: 10.1038/onc.2015.415.

58. Galluzzi L, Kepp O, Kroemer G. MLKL regulates necrotic plasma membrane permeabilization. Cell Res. 2014;24(2):139–40. doi: 10.1038/cr.2014.8.

59. Xia B, Fang S, Chen X, Hu H, Chen P, Wang H, et al. MLKL forms cation channels. Cell Res. 2016;26(5):517–28. doi: 10.1038/cr.2016.26.

60. Bolger AM, Lohse M, Usadel B. Trimmomatic: a flexible trimmer for Illumina sequence data. Bioinformatics. 2014;30(15):2114–20. doi: 10.1093/bioinformatics/btu170.

61. Chen S, Zhou Y, Chen Y, Gu J. fastp: an ultra-fast all-in-one FASTQ preprocessor. Bioinformatics. 2018;34(17):i884–i90. doi: 10.1093/bioinformatics/bty560.

62. Kim D, Langmead B, Salzberg SL. HISAT: a fast spliced aligner with low memory requirements. Nat Methods. 2015;12(4):357–60. doi: 10.1038/nmeth.3317.

63. Li H, Handsaker B, Wysoker A, Fennell T, Ruan J, Homer N, et al. The Sequence Alignment/Map format and SAMtools. Bioinformatics. 2009;25(16):2078–9. doi: 10.1093/bioinformatics/btp352.

64. Anders S, Pyl PT, Huber W. HTSeq--a Python framework to work with high-throughput sequencing data. Bioinformatics. 2015;31(2):166–9. doi: 10.1093/bioinformatics/btu638.

65. Pertea M, Kim D, Pertea GM, Leek JT, Salzberg SL. Transcript-level expression analysis of RNA-seq experiments with HISAT, StringTie and Ballgown. Nat Protoc. 2016;11(9):1650–67. doi: 10.1038/nprot.2016.095.

66. Garcia-Alcalde F, Okonechnikov K, Carbonell J, Cruz LM, Gotz S, Tarazona S, et al. Qualimap: evaluating next-generation sequencing alignment data. Bioinformatics. 2012;28(20):2678–9. doi: 10.1093/bioinformatics/bts503.

67. Yousif A, Drou N, Rowe J, Khalfan M, Gunsalus KC. NASQAR: a web-based platform for high-throughput sequencing data analysis and visualization. BMC Bioinformatics. 2020;21(1):267. doi: 10.1186/s12859-020-03577-4.

